# Augmented Reality Recoloring Influences Taste Expectations and Can Modulate Pre-Existing Taste Without Reliably Eliciting Gustatory Sensations in Neutral-Tasting Water

**DOI:** 10.64898/2026.12.23.776529

**Authors:** Killian Duay, Christian Sandor

## Abstract

Augmented reality (AR) provides new opportunities to manipulate the visual appearance of foods and beverages and investigate cross-modal influences on taste perception. We examined whether AR-based recoloring of a neutral beverage could elicit specific taste sensations in the absence of corresponding gustatory stimulation. Participants viewed and tasted water recolored in red, green, blue, or yellow through an AR head-mounted display, as well as dichoptic color combinations, and reported taste expectations before consumption and perceived taste after consumption. AR recoloring produced color-dependent taste expectations partly consistent with established color-taste associations. However, these expectations did not reliably translate into taste sensations after consumption, with taste ratings remaining relatively low across the AR-recolored water conditions. In an additional experiment, red AR recoloring significantly increased perceived sweetness in sweetened water, suggesting that AR recoloring can modulate an existing gustatory sensation. These findings indicate that AR recoloring can influence taste expectations and modulate existing tastes, but may be insufficient to reliably induce a specific taste from a neutral base solution. Nevertheless, exploratory individual-level analyses revealed that a small subset of participants reported relatively high taste ratings in some AR-recolored water conditions, suggesting possible individual differences that warrant further investigation.

## Introduction

Associations between colors and tastes have been extensively investigated. The visual perception of a particular color can lead individuals to associate it with, or expect, a specific taste. More specifically, red and pink are commonly associated with sweetness; green, yellow, and black with sourness or bitterness; and white or blue with saltiness^1–5^. Although these associations may vary across individuals and cultures^4^, they appear to be robust and widely observed. While these studies have primarily examined color-taste associations and expectations, they have not investigated changes in taste perception itself.

Beyond these associative effects, experimental research has more directly demonstrated cross-modal transfer effects from vision to taste. Early studies relying on food coloring showed that altering the color of foods and beverages could influence flavor identification or discrimination and modify perceived sweetness in already flavored or sweetened products^6–13^. Comparable effects have been reported for wine, for which visual color manipulations influenced sweetness judgments and flavor-related descriptions^14–16^, as well as for changes in ambient illumination^17,18^.

More recently, technological approaches have enabled visual appearance to be manipulated without physically modifying the consumed product. Projection mapping has been used to alter the hue and chroma of foods, resulting in changes in perceived sweetness and saltiness^19^. Similarly, glasses featuring LEDs have been used to modify the apparent color of beverages, influencing perceived flavor or taste^20^. Virtual reality (VR) has also enabled the creation of environments in which a virtual food or beverage is spatially aligned with a real-world counterpart, thereby replacing its visual appearance within the virtual scene. Previous VR studies have shown that manipulating the visual appearance of foods and beverages can alter taste and flavor perception, including through changes in apparent color, visual properties, or virtual substitution of the consumed product^21–25^. While VR has enabled novel and promising findings, augmented reality (AR) provides a means of investigating cross-modal transfers in an even more ecologically realistic experimental setting. Whereas VR immerses participants in a fully virtual environment, AR can preserve the real-world context while selectively altering the appearance of the consumed food or beverage. Consequently, AR enables naturalistic and dynamic experiences in which participants may remain unaware of the visual manipulation^26,27^, potentially strengthening cross-modal transfer effects. Prior AR studies have shown that altering the visual appearance or properties of foods can modify perceived food qualities and sensory experience^26,27^. AR has also been combined with additional sensory manipulations, such as olfactory stimulation, to influence perceived flavor^28^, while manipulating the apparent size of food has affected perceived satiety^29^. Finally, electrical stimulation of the tongue has been shown to alter taste perception, either in combination with visual manipulations or independently. Such stimulation can induce salty, sour, bitter, or flavored sensations from plain water and can also enhance perceived saltiness or spiciness^30–34^.

Previous studies have demonstrated that visual manipulations can influence taste perception. However, these effects have predominantly been observed for foods or beverages that already possessed an inherent taste or flavor. Studies reporting taste-like percepts from neutral bases such as plain water have relied on additional sensory stimulation, including electrical or olfactory cues. Therefore, it remains unclear whether visual manipulation alone can induce a specific taste when no corresponding gustatory stimulus is physically present. Moreover, although AR-based studies on food perception have begun to emerge, they remain limited compared to studies using physical coloring, projection mapping, or VR. To the best of our knowledge, it has not yet been demonstrated that AR can elicit specific taste sensations, such as sweetness, saltiness, bitterness, or sourness, through color manipulation alone.

In the present study, we investigated vision-to-taste cross-modal transfer using AR recoloring of neutral water. Specifically, we examined whether recoloring plain water could induce perceptions of sweetness, saltiness, sourness, or bitterness, and whether color-dependent taste expectations before consumption would correspond to tastes perceived after consumption. To address these questions, we designed an experiment in which participants wore a head-mounted display (HMD), observed and tasted AR-recolored plain water, and reported both their taste expectations prior to drinking and their perceived taste and liking after consumption. Additionally, we investigated dichoptic presentation conditions enabled by the HMD, in which different colors were presented independently to the two eyes. Previous studies have shown that when two fundamental opponent colors (i.e., red and green, or blue and yellow) are presented dichoptically, a phenomenon sometimes referred to as “impossible colors” may occur, resulting in an altered percept in which observers may experience a novel chromatic sensation or a color percept that is difficult to describe^35–37^. These conditions allowed us to explore whether such unconventional visual experiences could also influence taste expectations or perception. Based on previous studies of color-taste associations, we hypothesized that red recoloring would elicit sweetness, green and yellow recoloring would elicit sourness or bitterness, and blue recoloring would elicit saltiness. No specific hypotheses were formulated for the dichoptic conditions, given the lack of previous evidence on their potential effects on taste perception. The results showed that AR recoloring elicited color-dependent taste expectations before consumption, but provided no convincing evidence that it reliably induced corresponding taste sensations when applied to otherwise neutral water. However, an additional experiment showed that AR recoloring could enhance perceived sweetness when it was already physically present in the beverage. These findings indicate that AR-based recoloring can modulate existing gustatory sensations, but may be insufficient on its own to reliably elicit a specific taste from a neutral base solution. Nevertheless, individual-level analyses suggested that AR recoloring may have elicited taste sensations in a small subset of participants, highlighting the possibility of substantial interindividual variability in susceptibility to such cross-modal effects.

## Results

### Differences in ratings between the baseline and experimental conditions

Participants rated expected sweetness, saltiness, and sourness/bitterness before tasting and the same dimensions after tasting using continuous sliders ranging from 0 (not at all) to 10 (extremely). Sour and bitter were treated as a single judgment as these taste qualities are often associated, confused, or misidentified^38,39^. Participants evaluated eleven conditions: sweet, salty, bitter, and neutral (plain water) solutions; a control condition; and six AR-recolored plain-water conditions, comprising four single-color conditions (red, blue, green, and yellow) and two dichoptic conditions (green-red and blue-yellow). The plain water condition served as the baseline for comparisons. Figure 1 presents the mean differences in taste ratings relative to plain water, averaged across participants, with positive values indicating higher ratings than those reported for plain water.

**Figure 1.**
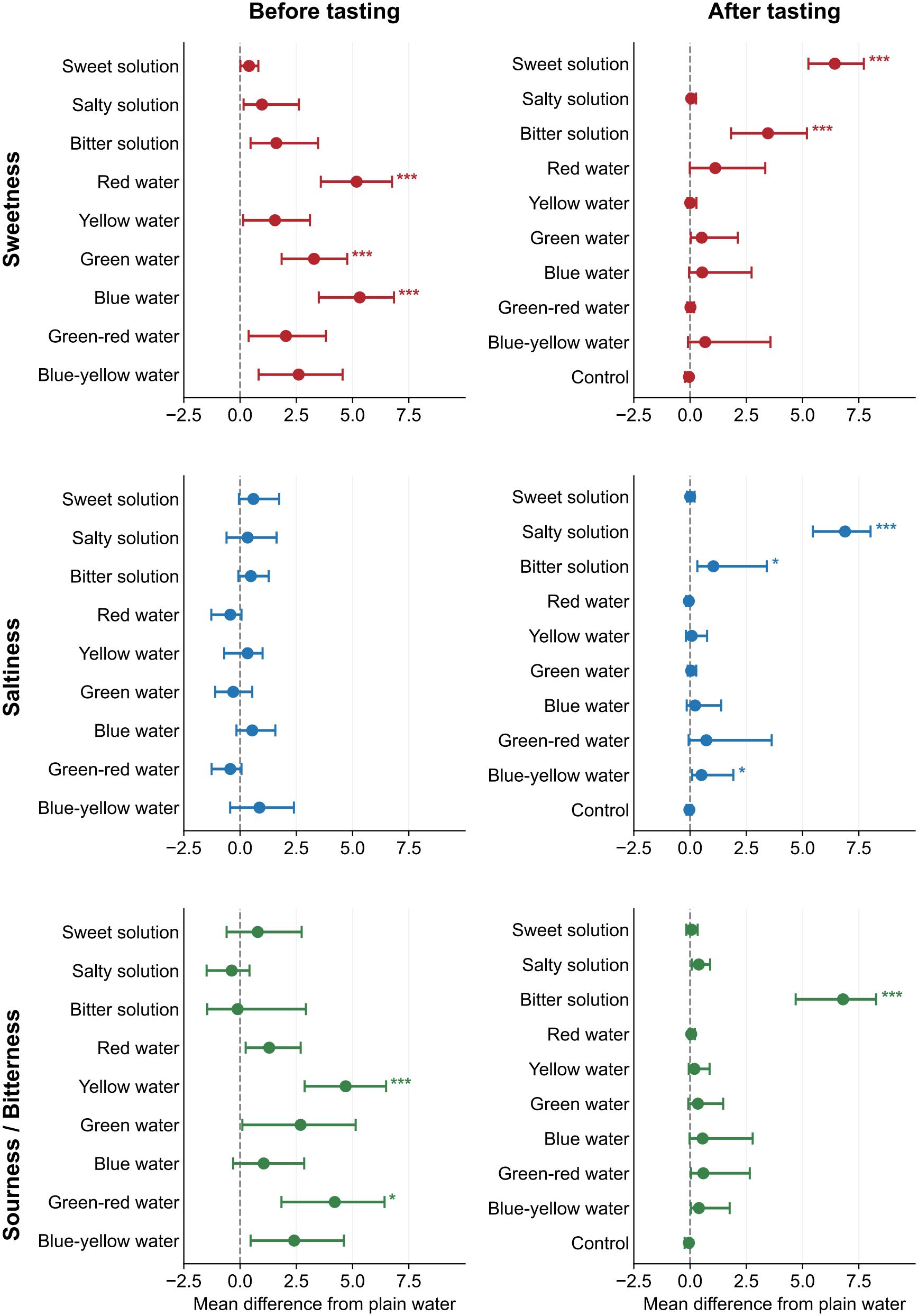
Differences in expected (before tasting) and perceived (after tasting) sweetness, saltiness, and sourness/bitterness ratings between each experimental condition and plain water, averaged across participants. Positive values indicate higher ratings than plain water, while negative values indicate lower ratings. Points represent mean differences, and horizontal error bars indicate 95% confidence intervals. Asterisks indicate significant differences between the conditions and the plain water: * *p* < 0.05 and *** *p* < 0.001. See the Methods section for details on the statistical analysis.

Before tasting, several significant differences were observed in the expected taste ratings for the AR-recolored water conditions compared to plain water. Red water elicited significantly higher expected sweetness (*p* < 0.001; 95% CI of the difference = [3.589, 6.753]), as did green water (*p* < 0.001; 95% CI = [1.847, 4.762]) and blue water (*p* < 0.001; 95% CI = [3.499, 6.841]). Yellow water elicited significantly higher expected sourness/bitterness (*p* < 0.001; 95% CI = [2.868, 6.491]). Similarly, the dichoptic green-red condition elicited significantly higher expected sourness/bitterness (*p* < 0.05; 95% CI = [1.839, 6.421]). Otherwise, no further significant differences in expected taste ratings were observed between the experimental conditions and plain water.

After tasting, the sweet solution elicited significantly higher sweetness ratings than plain water (*p* < 0.001; 95% CI = [5.259, 7.723]), while the salty solution elicited significantly higher saltiness ratings (*p* < 0.001; 95% CI = [5.453, 8.021]). The bitter solution elicited significantly higher sourness/bitterness (*p* < 0.001; 95% CI = [4.693, 8.269]), sweetness (*p* < 0.001; 95% CI = [1.821, 5.192]), and saltiness (*p* < 0.05; 95% CI = [0.322, 3.408]) ratings compared to plain water. In contrast, no significant differences in sweetness, saltiness, or sourness/bitterness ratings were observed between any of the four standard AR-recolored water conditions and plain water after tasting. Among the dichoptic conditions, green-red water did not elicit any significant differences, while blue-yellow water elicited significantly higher saltiness ratings than plain water (*p* < 0.05; 95% CI = [0.093, 1.923]), although the magnitude of this difference was marginal (observed mean difference = 0.507 on a 0-10 scale). No significant differences were observed for the control condition.

### Comparisons of ratings within each experimental condition

In addition to comparisons with the baseline, we analyzed differences in ratings within each experimental condition. Figure 2 presents the taste ratings for each condition, averaged across participants.

**Figure 2.**
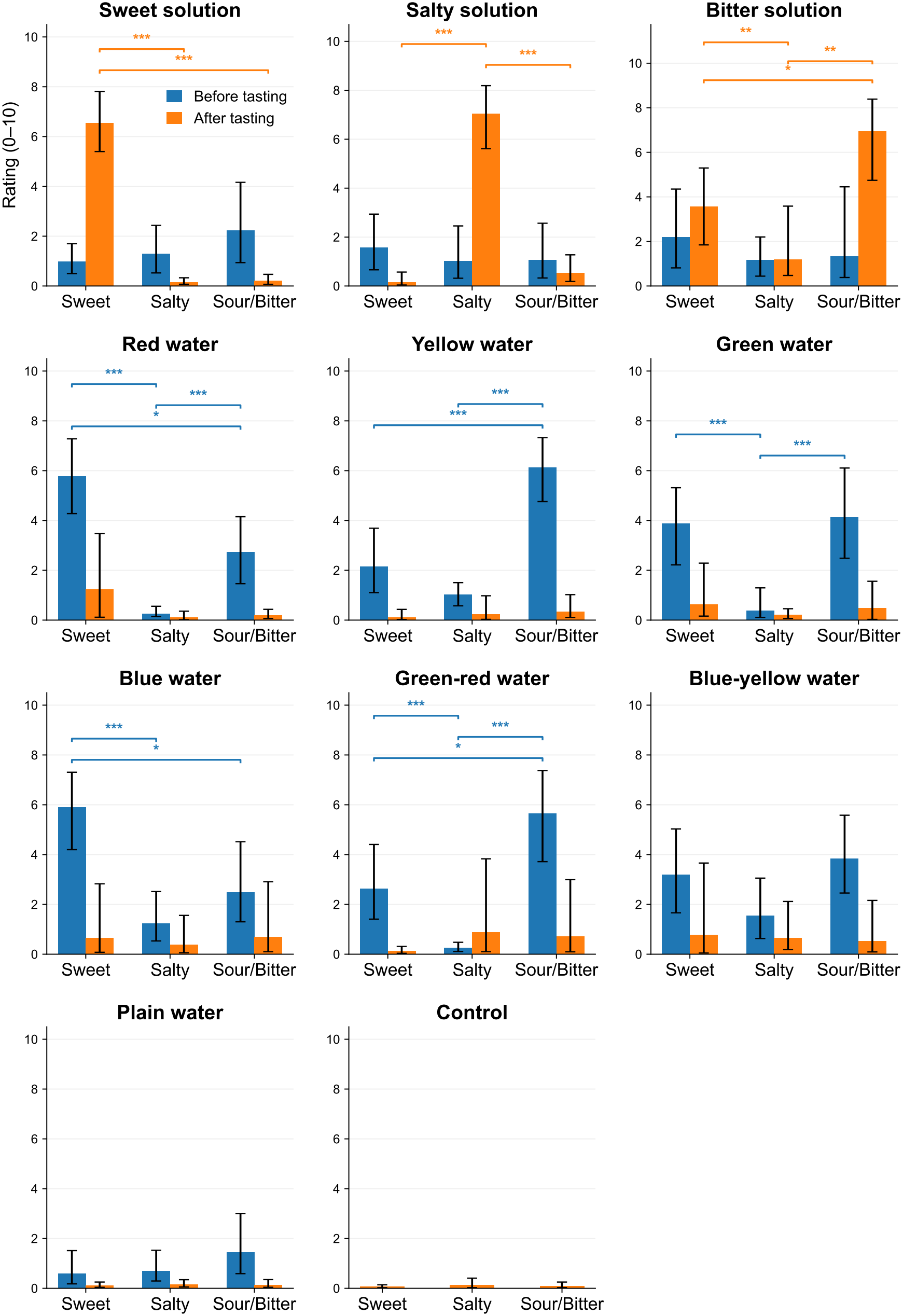
Taste ratings for each condition, averaged across participants. Blue bars represent expected taste ratings before tasting, whereas orange bars represent the taste actually perceived after tasting. For the control condition, only post-tasting ratings were collected. The vertical axis represents the perceived intensity of the different tastes, as reported by participants using continuous sliders ranging from 0 to 10. Asterisks indicate significant differences among the taste dimensions: * *p* < 0.05, ** *p* < 0.01, and *** *p* < 0.001. Error bars represent 95% confidence intervals. See the Methods section for details on the statistical analysis.

For the sweet solution, sweetness ratings after tasting were significantly higher than both saltiness (*p* < 0.001; 95% CI of the difference = [5.196, 7.677]) and sourness/bitterness (*p* < 0.001; 95% CI = [5.267, 7.667]). Similarly, for the salty solution, saltiness ratings were significantly higher than sweetness (*p* < 0.001; 95% CI = [5.474, 8.074]) and sourness/bitterness (*p* < 0.001; 95% CI = [5.234, 7.751]). For the bitter solution, sourness/bitterness ratings were significantly higher than sweetness (*p* < 0.05; 95% CI = [0.033, 6.220]) and saltiness (*p* < 0.01; 95% CI = [1.574, 7.614]), while sweetness was also rated significantly higher than saltiness (*p* < 0.01; 95% CI = [0.884, 4.249]). No significant differences among the three expected taste ratings were observed before consumption for any of these solutions. Likewise, no significant differences were observed for plain water before and after tasting, and for the control after tasting.

Before drinking the AR-recolored water conditions, several significant differences were observed among the expected taste ratings. Red water elicited significantly higher expected sweetness than sourness/bitterness (*p* < 0.05; 95% CI = [0.453, 5.552]) and saltiness (*p* < 0.001; 95% CI = [4.006, 7.078]). Yellow water elicited significantly higher expected sourness/bitterness than sweetness (*p* < 0.001; 95% CI = [1.857, 6.026]) and saltiness (*p* < 0.001; 95% CI = [4.052, 6.282]). For green water, both expected sourness/bitterness (*p* < 0.001; 95% CI = [2.143, 5.824]) and sweetness (*p* < 0.001; 95% CI = [1.422, 5.048]) were significantly higher than saltiness. Finally, blue water elicited significantly higher expected sweetness than saltiness (*p* < 0.001; 95% CI = [2.075, 6.623]) and sourness/bitterness (*p* < 0.05; 95% CI = [0.109, 5.276]). For the dichoptic green-red condition, expected sourness/bitterness was significantly higher than both saltiness (*p* < 0.001; 95% CI = [3.476, 7.173]) and sweetness (*p* < 0.05; 95% CI = [0.750, 5.626]), while sweetness was also significantly higher than saltiness (*p* < 0.001; 95% CI = [1.175, 4.103]). No significant differences were observed among expected taste ratings for the blue-yellow condition.

Despite these differences in expected taste, no significant differences between the sweetness, saltiness, and sourness/bitterness ratings were observed after tasting for any of the AR-recolored water conditions.

### Post-experiment questionnaire

Figure 3 presents the results of the post-experiment questionnaire, which assessed the realism and plausibility of the AR manipulation and participants’ awareness of the recoloring and experimental purpose. Full item descriptions are provided in Supplementary Methods 2 online.

**Figure 3.**
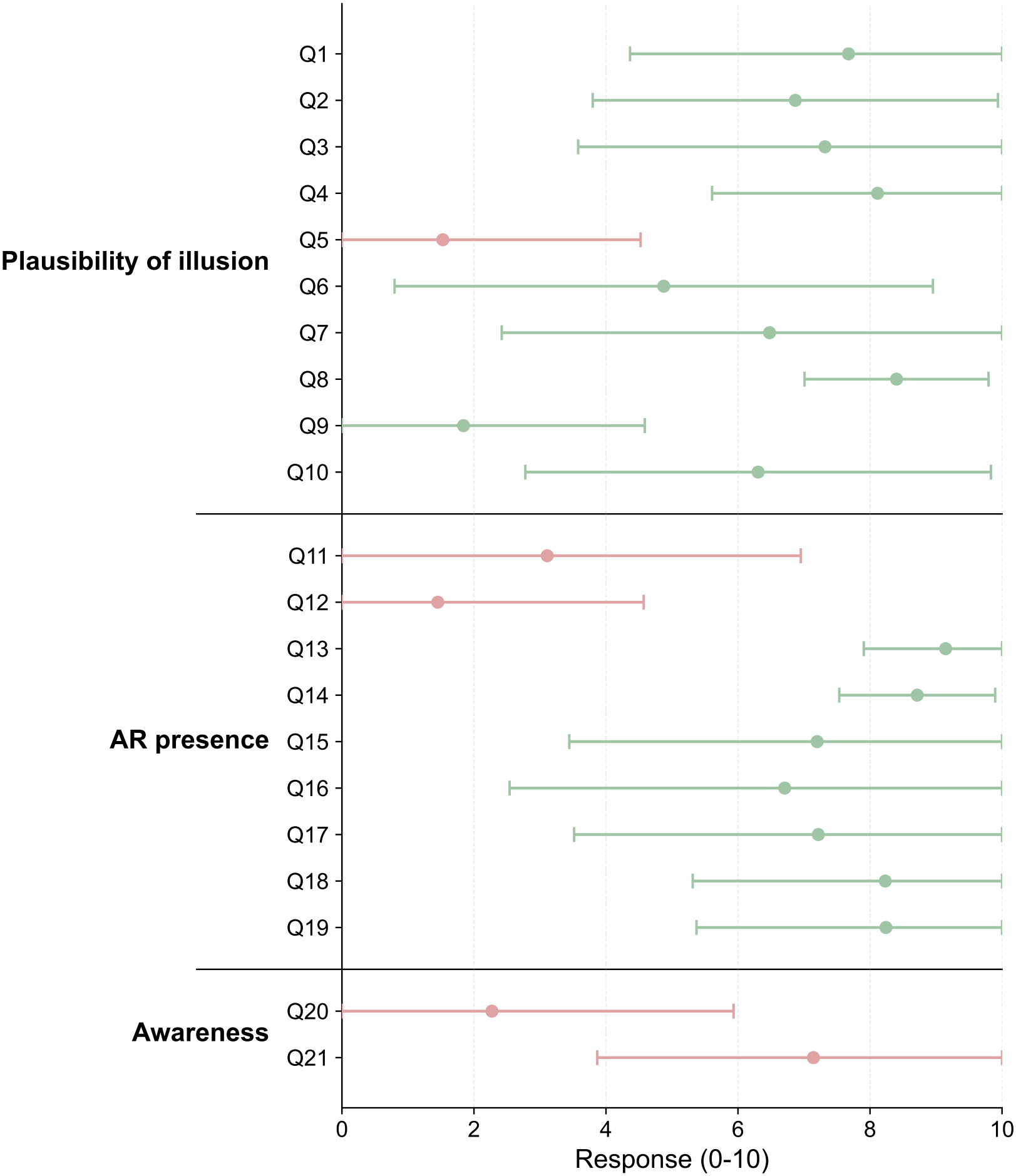
Responses to the post-experiment questionnaire items, averaged across participants. The item identifiers shown on the vertical axis correspond to the questions detailed in Supplementary Methods 2 online. The items are grouped into three categories (plausibility of the illusion, AR presence, and awareness). Points represent the mean responses across participants, while the horizontal bars indicate the standard deviation. To facilitate interpretation of the results, red color indicates items for which values closer to 0 reflect greater visual realism and lower awareness of the AR color manipulation and of the actual purpose of the experiment. Green color indicates the opposite coding direction, with values closer to 10 reflecting higher visual realism and lower awareness. See the Methods section for details on the statistical analysis.

Responses indicated generally high perceived realism and low awareness of the manipulation. Participants gave high ratings to positively coded realism items and low ratings to negatively coded items, with the exception of Q9 (“The taste appeared coherent with the color.”) and Q21 (“I understood that the purpose of the study was to modify my perception of taste.”). Overall, the results suggest that participants were unaware that the beverages were being recolored using AR. However, participants reported relatively high agreement with the statement that they had understood the purpose of the study to be the modification of their taste perception. This finding contrasts with the generally low reported awareness of AR recoloring, suggesting a distinction between recognizing the potential intention to influence taste perception and identifying the specific visual manipulation employed.

In addition, ten of the twelve participants (83.3%) reported that they had not realized that the beverages were being recolored using AR, and all twelve participants reported that they had not seen the actual contents of the glass outside the HMD.

### Additional results: liking ratings and perceived colors

Participants were also asked to rate their liking of each beverage and report its perceived color. These assessments were considered secondary outcomes and are therefore presented in full in Supplementary Methods 3 and 4 online, respectively.

Liking differed primarily for the salty solution, which was rated significantly less favorably than the sweet solution, red water, green water, blue water, green-red water, blue-yellow water, plain water, and the control condition. No significant differences were observed among the remaining comparisons.

With one exception, perceived color reports were generally consistent with the intended visual manipulation. Beverages without AR recoloring were predominantly described using transparent or achromatic terms, while blue and green water were unanimously described as blue and green, respectively. Red water was most often described as orange (83.3%), whereas yellow water was most frequently described as yellow (66.7%).

The dichoptic conditions produced substantially more heterogeneous percepts, including combinations of both colors, dominance of a single color, intermediate appearances, or different colors perceived in each eye. Full individual responses and descriptive frequencies are provided in Supplementary Methods 4 online.

## Discussion

Overall, AR recoloring elicited color-dependent taste expectations before consumption, partly consistent with established color-taste associations, but did not reliably induce corresponding taste sensations after consumption.

The control conditions indicated that participants could accurately distinguish the presence or absence of the relevant tastes. After consumption, the sweet, salty, and bitter solutions were predominantly rated according to their physically present tastes, with ratings significantly higher than those of plain water for the corresponding taste dimensions, whereas plain water and the control condition received very low taste ratings. The bitter solution nevertheless elicited some sweetness and saltiness responses, with ratings also significantly higher than those of plain water. The sweetness responses may be explained by the presence of the sweeteners acesulfame K (E950) and sucralose (E955) in the Schweppes Indian Tonic Zero used in this condition, while carbonation may have contributed to the saltiness responses, as it has been shown to alter taste perception^40^. A stimulus containing isolated quinine was not used as the added-taste conditions were secondary control conditions intended primarily to verify that participants could accurately perceive the different taste categories. Before consumption, taste expectations for the three added-taste solutions were low and did not differ significantly between taste dimensions or from plain water, consistent with their visual resemblance to plain water. Together, these outcomes indicate that participants correctly perceived tastes when physically present and did not associate the appearance of plain water with a specific taste. The results for the control condition further suggest that the green food coloring used for image segmentation and AR recoloring (see Methods section) did not introduce a detectable change in perceived taste ratings compared with plain water.

A different pattern emerged for the AR-recolored water conditions. Pre-consumption taste expectations partially supported our hypotheses. Consistent with our prediction, expected sweetness ratings were significantly higher than the other taste dimensions for the red-water condition. Moreover, expected sweetness was significantly higher than for plain water, indicating that red recoloring elicited an increased expectation of sweetness. It should be noted, however, that the red-water condition was predominantly perceived as orange rather than red (83.3% of participants). Although this discrepancy limits the attribution of the observed effect specifically to red, it does not necessarily challenge the broader interpretation of our findings, as orange and reddish-orange hues have also been associated with sweetness in previous studies^1,4,5^. Similarly, expected sourness/bitterness ratings were significantly higher than the other dimensions for the yellow-water condition and significantly higher than for plain water. However, participants expected the green water to taste both sweet and sour/bitter: both dimensions were rated significantly higher than saltiness, with no significant difference between sweetness and sourness/bitterness. Compared with plain water, however, only expected sweetness was significantly higher, suggesting that the expectation of sourness/bitterness was less robust. Although we hypothesized that green water would primarily be expected to taste sour or bitter, participants also appeared to anticipate a sweet taste. While the literature predominantly reports associations between green and sour or bitter tastes, associations between green and sweetness have also been observed^1,4^, which may partly account for our findings. Moreover, expected sweetness ratings were significantly higher than the other dimensions for blue water, and significantly higher than for plain water, whereas we had predicted that blue recoloring would create an expectation of saltiness. This discrepancy may reflect cultural differences. Although the literature commonly associates blue with saltiness^1–3,5^, Wan et al.^4^ showed that blue was primarily associated with saltiness in Asian countries but with sweetness in the United States of America. While their study did not report results for European populations, similar associations could plausibly occur in Europe, where the present study was conducted. However, our results do not allow us to establish this interpretation with certainty, and future work should examine this possibility directly.

For the dichoptic green-red-water condition, taste expectations were primarily sour/bitter and sweet, with both dimensions rated significantly higher than saltiness and sourness/bitterness also rated significantly higher than sweetness. Compared with plain water, however, only expected sourness/bitterness was significantly higher, while expected sweetness did not differ significantly from the baseline. These results appear to combine the response patterns observed in the standard red and green conditions, in which relatively high ratings of sweetness and sourness/bitterness were observed. Similarly, the dichoptic blue-yellow-water condition appeared to combine the response patterns of the independent blue and yellow conditions. In this case, no significant differences were observed among the three taste dimensions, nor were any ratings significantly different from those of plain water, suggesting that the significantly higher sourness/bitterness ratings observed for yellow water may have counterbalanced the significantly higher sweetness ratings observed for blue water.

However, these findings do not demonstrate that a unique percept generated by dichoptic color presentation elicited a unique taste expectation. The results may instead reflect heterogeneity in participants’ color percepts. Indeed, analysis of participants’ perceived color reports showed that AR recoloring was generally perceived as intended in the standard presentation conditions. By contrast, responses in the dichoptic conditions were heterogeneous and appeared to reflect several distinct types of percepts: cancellation of the two opponent colors, resulting in a gray percept; dominance of a single color; simultaneous perception of both colors; or distinct color percepts in the two eyes. These perceptual outcomes are consistent with those reported in previous studies involving different chromatic stimuli presented dichoptically or binocularly^41–47^. Consequently, the present results do not allow us to conclude with certainty that participants experienced an “impossible color” or a genuinely novel color percept, nor that such a presentation mode elicited novel taste expectations. Future studies could replicate these conditions using devices capable of higher-fidelity chromaticity and luminance reproduction, rigorous color-discrimination tasks, and substantially larger participant samples. Previous work has suggested that isoluminant presentation, strict control of opponent hues, and the consideration and discrimination of multiple response types across large participant samples are important for obtaining conclusive results^35–37,41–47^. Such methodological requirements were not feasible in the present study given its primary objectives, the already large number of experimental conditions and tasks, and the use of an HMD involving real-time image processing and recoloring. These findings should therefore be considered as exploratory.

Most importantly, the tastes actually reported after consumption in the AR-recolored water conditions consistently failed to support our hypotheses. Across all six standard and dichoptic presentation conditions, ratings were relatively low for sweetness, saltiness, and sourness/bitterness, and no significant differences were observed among the three taste dimensions. Comparisons with plain water further supported these findings, as no significant differences from the baseline were observed for any taste dimension across the AR-recolored water conditions, with the sole exception of the dichoptic blue-yellow condition, which elicited significantly higher perceived saltiness than plain water. However, the magnitude of this difference was marginal (observed mean difference = 0.507 on a 0-10 scale), making it difficult to interpret this isolated finding as meaningful evidence supporting our hypotheses.

Taken together, these findings suggest that although colors elicited pre-consumption taste expectations that were partly consistent with our hypotheses, these expectations did not reliably translate into corresponding taste sensations after consumption. At first glance, this outcome contrasts with numerous previous studies that, although using different apparatuses and methods, have demonstrated that altering color can modify perceived taste^9–16,19,21^.

One possible explanation is that AR manipulation and recoloring were perceptible or insufficiently realistic, thereby disrupting the illusion and reducing its potential influence on perceived taste. However, the post-experiment questionnaire does not support this explanation. Participants generally judged the experience to be realistic and well implemented, and a large majority did not realize that the beverages were being recolored in AR and believed that the displayed liquid colors corresponded to their actual physical appearance. Nevertheless, participants reported relatively high agreement with the statement that they had understood the study’s purpose to be the modification of their taste perception. This may simply reflect their inference of the broader experimental objective from being repeatedly asked to taste and evaluate different beverages, without necessarily recognizing that this objective was being pursued through AR-based recoloring. Consequently, although such awareness may have influenced their responses, it does not necessarily imply that participants identified the intended effects of the individual experimental conditions or adjusted their taste ratings accordingly. Nevertheless, because the questionnaire was administered after participants had been informed of the AR manipulation, the possibility that the debriefing influenced their retrospective responses cannot be excluded.

Another possible explanation is that a specific taste cannot be reliably elicited from an otherwise neutral solution, or not through AR manipulation. Indeed, studies that demonstrated taste alterations through the recoloring of foods or beverages have consistently featured base products that already possessed an inherent flavor^9–16,19,21^. Moreover, they have typically relied on techniques such as physical food coloring or projection mapping rather than AR to investigate such cross-modal effects.

To further examine this explanation, we conducted an additional experiment. The complete experimental protocol and results are presented in Supplementary Methods 5 online. This additional experiment partially replicated the approach used in the main experiment but focused exclusively on sweetness ratings for beverages containing different sugar concentrations and presented either with red AR recoloring or with the visual appearance of plain water. The results showed that, at an equivalent sugar concentration, solutions recolored red in AR were rated significantly sweeter than solutions presented with a plain-water appearance. These findings support the interpretation that AR-based visual manipulation can produce cross-modal transfer effects and enhance perceived sweetness when sweetness is already physically present, whereas its ability to reliably elicit an entirely new or specific taste from a completely neutral base solution remains unestablished. Moreover, these findings suggest that modern AR techniques can reproduce effects previously obtained using more traditional approaches such as physical food coloring.

Furthermore, as an exploratory analysis, we examined the results at the individual-participant level in addition to the primary analysis focusing on general response trends and statistical differences across the full participant sample. Although no significant differences were observed among taste dimensions or, with one minor exception, compared with plain water, sweetness, saltiness, and sourness/bitterness ratings in the AR-recolored water conditions were nevertheless non-zero and differed numerically from those observed in the plain-water and control conditions. Our supplementary analysis revealed that two participants provided comparatively high sweetness, saltiness, or sourness/bitterness ratings in several AR-recolored water conditions, including substantial numerical differences from plain water. Although these descriptive observations do not establish the presence of cross-modal transfer effects, they suggest that such effects may have occurred in some individuals. Individual results for these two participants are presented in Supplementary Methods 6 online. Although this pattern was observed in only two of the 12 participants, we believe it is worth reporting.

The post-experiment questionnaire revealed a clear overall pattern regarding the realism and plausibility of the illusion created by our AR implementation, including among these two participants. These results suggest that differences in the perceived technical quality or realism of the AR experience may not fully account for the individual variations observed. Instead, specific psychological traits may potentially increase susceptibility to cross-modal transfer in some individuals. Beyond technical system fidelity, psychological traits such as empathy, locus of control, and field independence have been reported to influence the sense of presence in AR and VR experiences^48,49^. In a study examining physiological and psychophysical responses to the illusion of burning hands in AR, Eckhoff et al.^50^ further suggested that such personality traits may modulate not only presence but also cross-modal transfer effects. However, assessing such psychological factors requires substantially larger participant samples to obtain statistically significant results^51^. Future studies could investigate this possibility and determine whether psychological traits influence vision-to-taste cross-modal transfer, potentially helping to explain why AR recoloring of otherwise neutral base solutions may elicit particular taste sensations in some individuals but not others.

Finally, liking was largely unaffected by AR recoloring. This result is consistent with the relatively low taste ratings observed after consumption in the AR-recolored water conditions. Likewise, in the additional experiment, liking did not differ between recolored and plain-appearance sweetened water despite the recolored solution being perceived as significantly sweeter. One possible explanation is that the magnitude of this difference was insufficient to produce a corresponding change in liking.

The present study has several limitations. Except in the additional experiment, we did not test already flavored base solutions. Furthermore, the additional experiment examined only one color and one taste dimension. These choices were made to avoid further increasing the complexity of the experimental protocol and overburdening participants, who already completed a large number of tasks and judgments. Nevertheless, future work could investigate additional combinations of visual and gustatory conditions to further characterize vision-to-taste transfer in AR. In particular, it would be informative to compare the effects of different colors on perceived sweetness in already flavored beverages and to investigate effects on other taste and flavor dimensions.

The contributions and potential implications of this study are multiple. First, we showed that AR can be used to dynamically recolor foods and beverages and modulate taste expectations and perceived taste in flavored drinks. Although our present technical implementation relied on green food coloring to enable image segmentation and AR recoloring, more advanced future implementations may overcome this requirement. Second, although we did not find convincing statistical evidence of taste-induction effects from neutral base solutions at the group level, our findings suggest that such effects may occur in some participants, and we identify several directions for investigating this possibility more systematically. These outcomes may have several potential applications, including improving the palatability of hospital or diet foods, supporting dietary interventions and consumption regulation, contributing to food design and product development, and facilitating children’s acceptance of unfamiliar or disliked foods^26,27^. In terms of basic research, these findings also provide a framework for studying vision-to-taste cross-modal effects from new perspectives. In both cases, AR enables realistic, immersive, and dynamic manipulation of food and beverage appearance without altering the physical items or surroundings^26,27^, while allowing perceptual scenarios otherwise difficult to reproduce. Using a neutral base offers potential health benefits in practical applications and, in basic research, allows investigation of whether vision alone can induce taste without corresponding gustatory stimulation, providing a cleaner baseline and avoiding interactions with pre-existing flavors or ceiling effects.

In conclusion, AR-based recoloring influenced taste expectations and enhanced perceived sweetness in sweetened beverages, but provided no convincing evidence of reliably inducing specific taste sensations from neutral water. Exploratory individual-level findings nevertheless suggest potential interindividual differences that warrant further investigation. Future studies should examine the influence of cultural or psychological factors, and broader combinations of colors and gustatory stimuli to better understand vision-to-taste cross-modal interactions in AR.

## Methods

### Participants

A total of 12 participants (mean age = 24.50, SD = 3.73; 7 females, 4 males, 1 non-binary) took part in the research. Four participants reported having no prior experience with augmented reality, four reported having basic knowledge, two reported having advanced knowledge, and two reported being experts. Three participants were English speakers, while nine were French speakers. The investigation was carried out from July 21, 2026, to September 1, 2026, with participants recruited through onsite solicitation, emails, and flyers at the university during this interval. All participants were undergraduate students, graduate students, or postdoctoral researchers. Every participant successfully passed the Ishihara color vision assessment and exhibited normal or corrected-to-normal visual acuity. In addition, all participants reported no known taste disorders. The experimental design adhered to the Declaration of Helsinki and was approved by the Ethical Review Committee of Université Paris-Saclay. Informed written consent was obtained from all participants after the experimental protocols were thoroughly explained.

### Apparatus

The real-time AR experiment was conducted using a Canon MREAL X1 HMD (Canon, Japan), which supports video see-through AR. The HMD features two micro-OLED displays with a resolution of 1920 × 2160 pixels per eye, refresh rate of 120 Hz, and two cameras. The software implementing the AR system was developed using Notch (version 2026.1, build 1.0.0.210; 10bit FX Limited, UK), a platform for real-time interactive graphics and visual experiences. The application was run on a desktop computer (Dell Precision 3660; Dell, USA) running Windows 10 Pro (Microsoft, USA) and equipped with an NVIDIA GeForce RTX 4090 24 GB graphics processing unit (NVIDIA, USA) and a 13th Gen Intel(R) Core(TM) i9-13900K 3.00 GHz processor (Intel, USA). The HMD was connected to the computer via cable. An external monitor was also connected to the computer to allow the experimenter to control and monitor the experimental procedure.

The experiment was conducted in a room with fully covered windows to ensure consistent lighting conditions and stable AR image-processing results. The room contained a table on which the beverages to be tasted were presented and a chair on which participants were seated. A second, smaller table was positioned behind the participants and supported the computer running the AR system. A closed cabinet containing the beverages prepared in advance was also located behind the participants. The interior of the cabinet was not visible to them. Participants were instructed to remain seated and to keep their body orientation and attention directed toward the table in front of them throughout the experiment.

Participants’ responses were collected on a MacBook Air laptop (Apple M2, macOS Sequoia 15.2; Apple, USA), which was placed on the table in front of them at the appropriate stages of the experimental procedure. The software and graphical user interface used to collect responses were developed specifically for the experiment in Python (version 3.9) using the PyQt6 package. Participants did not remove the HMD when entering their responses on the laptop. The text and interface elements were displayed at a sufficiently large size to ensure that they could be easily read through the HMD displays and cameras.

The Canon MREAL X1 HMD does not fully enclose the user’s field of view and therefore does not completely block peripheral vision of the external environment. To address this limitation and fully occlude direct vision of the surroundings, such that the external environment was visible only through the HMD cameras and displays, we designed custom fabric masks that participants wore over their heads and that were attached to the outer edges of the HMD.

### Test colors selection

We based our choice of test colors on the associations between expected tastes and colors that are most consistently documented in the literature^1–3,5,52^. Consequently, we selected red, blue, yellow, and green. Although other colors could also have been included, constraints related to the number of experimental conditions, the overall duration of the experiment, and the total volume of liquid consumed by participants led us to restrict the study to these four widely documented colors.

Given that these colors correspond to the unique hues perceived by the human visual system^53^, we used their definitions as a basis for deriving precise color coordinates for our AR system. The four test hues were defined from specific wavelengths of visible light: 478 nm for blue, 542 nm for green, 574 nm for yellow, and an additive mixture of 95% 700 nm and 5% 478 nm for red. These values were derived from psychophysical studies that empirically established unique hues for an average observer through controlled perceptual measurements^53–55^.

Then, the conversion from wavelength to CIE 1931 xy chromaticity was performed through the CIE 1931 2*^◦^* standard observer color-matching functions. For each wavelength, the corresponding tristimulus values X, Y, and Z were obtained and normalized as *x* = *X/*(*X* + *Y* + *Z*) and *y* = *Y/*(*X* + *Y* + *Z*). Because these coordinates fell outside the sRGB gamut, each chromaticity was orthogonally projected onto the nearest edge of the sRGB gamut triangle in the CIE 1931 xy plane. The resulting in-gamut chromaticities were then converted to Oklab, at a fixed luminance, and subsequently expressed in OkLCH coordinates, which represents color in terms of lightness, chroma, and hue. This procedure yielded hue angles of approximately 26*^◦^* for red, 100*^◦^* for yellow, 142*^◦^* for green, and 263*^◦^* for blue. Lightness and chroma were then selected empirically to ensure that the final colors remained within the sRGB gamut, while maintaining identical lightness and chroma values across all colors. All tested color conditions are reported in Table 1.

**Table 1.** Experimental test colors. Lightness, chroma, and hue represent OkLCH coordinates.

| **Name** | **Lightness** | **Chroma** | **Hue** |
|---|---|---|---|
| Red | 0.71 | 0.1455 | 26° |
| Green | 0.71 | 0.1455 | 142° |
| Blue | 0.71 | 0.1455 | 263° |
| Yellow | 0.71 | 0.1455 | 100° |

### Image processing

We developed an AR system capable of modifying the appearance of liquids in real time. The system presents the real-world environment through the HMD cameras and displays while enabling real-time modification of the color of liquids contained in drinking glasses. The AR-based liquid recoloration was markerless and relied on a shader executed independently and in parallel for each pixel. Experimental trials involving AR recoloration used neutral-tasting water that had been dyed green using an odorless and tasteless food coloring suitable for liquids (BELISSIA Lebensmittelfarbe Grün, Rudler & Rocks GmbH, Germany). A volume of 0.20 mL of food coloring was added to a 0.5 L bottle of water and thoroughly mixed. This green coloration was subsequently used as the reference color in the shader-based AR recoloration process.

The test color (i.e., the color we want to apply to the liquid in an experimental trial) and the original pixel color (i.e., the input received from the camera) were defined in the perceptually uniform Oklab color space. The original pixel was converted from linear RGB to Oklab, from which its original lightness, *L*_original_, was extracted. The test color was defined in OkLCH using the specified test hue and chroma received as parameters, while its lightness was derived from the original pixel according to *L* = *L*_original_ *· L*_test_, where *L*_test_ is the intended test lightness received as a parameter as well (see Section “Test colors selection”). Since *L*_original_ is constrained to the range [0, 1], this formulation ensures that the final lightness does not exceed the upper limit defined in the test colors selection to remain within the sRGB gamut. The resulting test OkLCH color was converted to Oklab before interpolation with the original pixel. The test colors were initially specified in OkLCH and then converted to Oklab coordinates since OkLCH provided a more convenient representation for defining the test colors.

The AR recoloring shader operated on the camera image on a pixel-by-pixel basis and selectively modified image regions according to their relative green-channel contribution. For each original pixel, a greenness value was computed as *g* = *G−* max(*R, B*), where *R*, *G*, and *B* denote the linear RGB channel values. Thus, pixels in which the green channel strongly dominated the red and blue channels yielded larger positive greenness values, whereas pixels with little or no green dominance yielded values close to or below zero.

This greenness measure was converted into a continuous interpolation mask according to *m* = 1 *−g*. The final pixel output by the HMD was then obtained by linearly interpolating in Oklab space between the test color and the original pixel color as **Oklab**_final_ = (1 *−m*) *·* **Oklab**_test_ + *m·* **Oklab**_original_. Consequently, strongly green pixels produced small values of *m* and were therefore predominantly replaced by the test color, whereas pixels with progressively lower greenness retained an increasingly larger contribution from their original color. Oklab was chosen as its transformations to and from linear RGB rely on computationally efficient operations, making it particularly well suited for real-time shader implementation, while retaining a perceptual color representation comparable in purpose to more established color spaces such as CIELAB^56^. The interpolation strategy between the two colors was chosen to produce a visually realistic result that blends smoothly with the original video stream, in contrast to a direct replacement based on a binary threshold, which could introduce conspicuous visual artifacts. The aim of our AR system was to achieve the highest possible level of visual realism and naturalness, so that participants would perceive the displayed image as an unaltered view of the real world.

After interpolation, the resulting Oklab color was converted back to linear RGB. To limit out-of-gamut values while avoiding abrupt channel clipping and preserving a high degree of realism in the AR recoloration, a soft-knee compression was applied to the RGB triplet. Let *x* = max(*R, G, B*) denote the largest RGB component after conversion. Values for which *x ≤* 0.9 were left unchanged. For values above this knee point, the normalized excess was calculated as *u* = (*x−* 0.9)*/*(1 *−* 0.9), and the compressed maximum value was defined as *x^′^* = 0.9 + (1 *−* 0.9)*u/*(1 + *u*). This nonlinear mapping leaves values below the knee unaffected while progressively compressing values above it toward the upper display limit. Finally, all three RGB components were multiplied by the same scaling factor *x^′^/x*, thereby preserving their relative proportions while reducing the maximum channel value. Compared with independent channel clipping, this proportional compression reduces abrupt saturation artifacts and better preserves the chromatic relationships among the RGB components.

This process is illustrated in Fig. 4. Visual examples of the resulting AR recoloration are additionally provided as videos in Supplementary Video S1 online.

**Figure 4.**
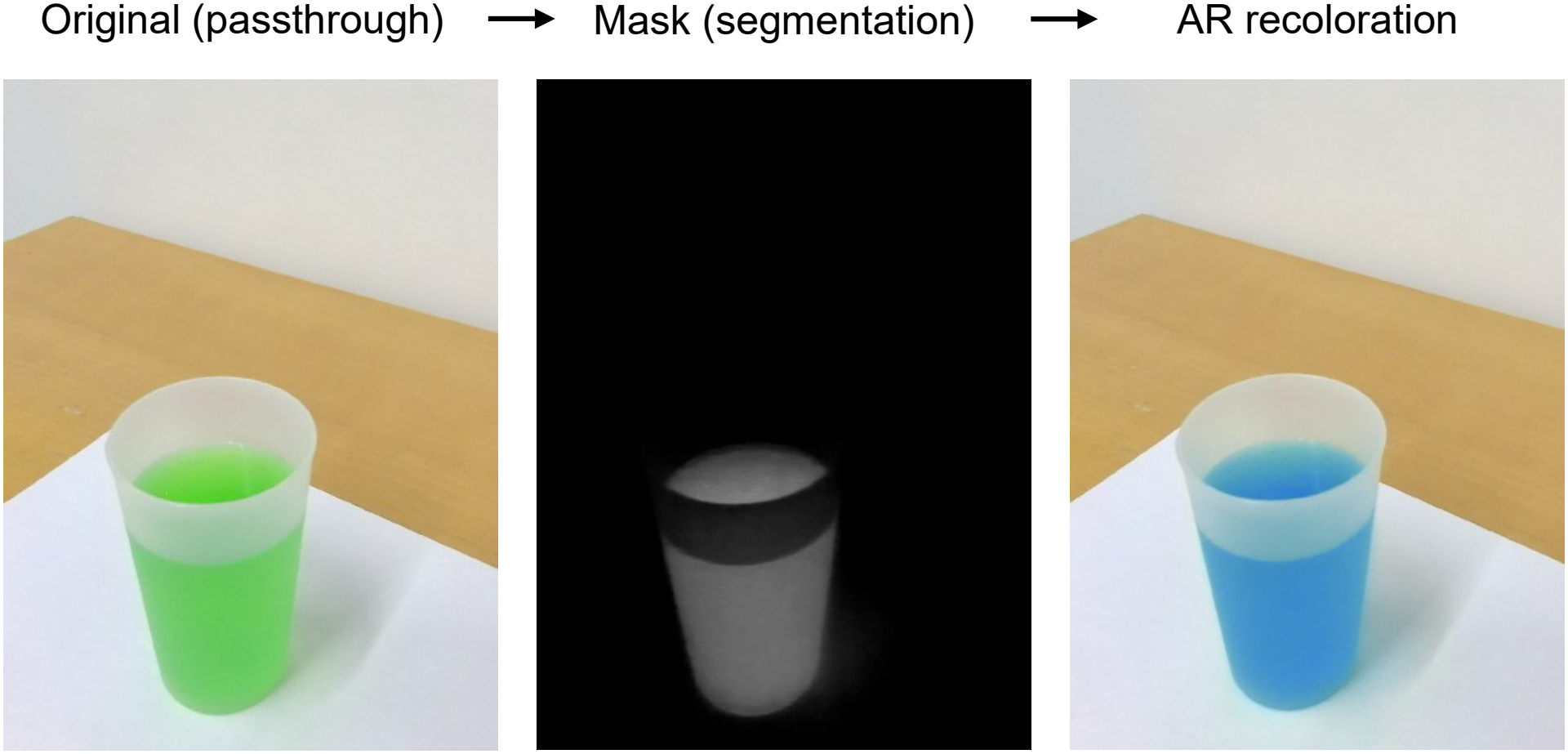
AR recoloration. The first image shows the original video feed, with the water dyed green using food-grade coloring, as it appears in the real world. The second image shows the mask and the result of the real-time liquid segmentation obtained by isolating greenness. The third image shows the resulting AR recoloration.

Although hue and chroma were strictly defined in the OkLCH color space, the final output displayed on the HMD screens was not calibrated using a colorimeter or spectroradiometer. This was due to the practical impossibility of performing such a calibration within our recoloring pipeline. As described above, the displayed pixel colors were adapted in real time based on the lightness of the original pixels and on a continuous blend between the original and test colors. Consequently, it was not possible to guarantee a precise final displayed color, as the resulting output necessarily depended on the continuously varying input video stream. We therefore prioritized visual realism and consistency with the objectives of the study over an exact reproduction of the predefined test colors, as enforcing fixed color values would have produced a more artificial appearance and potentially weakened the AR illusion experienced by participants. Moreover, given the aims of the study, we considered it sufficient for the displayed colors to remain within the intended broad color category rather than to reproduce a highly specific colorimetric target (e.g., “blue” rather than a precisely defined shade of blue).

### Stimuli

The beverages consisted of either plain water, water with an added taste (sweet, salty, or bitter) but no AR recoloration, or plain water with no added taste whose apparent color was altered in AR to red, green, blue, or yellow (see Section “Test colors selection”). In the plain-water and flavored-water conditions, no recoloration was applied; however, participants continued to wear the HMD, and the unaltered camera passthrough was displayed on the HMD screens. In addition to investigating the influence of these four basic colors on taste perception, we introduced two supplementary conditions combining them through dichoptic presentation enabled by the use of an HMD. We included *green-red* and *blue-yellow* dichoptic conditions among the tested color conditions. The two colors within each pair were randomly assigned to the left and right eyes across participants and corresponded to the same primary colors described in the “Test colors selection” section. Finally, a control condition was also included in which participants consumed water containing the food coloring required for AR segmentation without visual information, with the HMD displaying a black image to both eyes. Table 2 summarizes the experimental stimuli and conditions and also reports the concentrations of the added flavoring substances used in the flavored-water conditions. Figure 5 presents all experimental stimuli as viewed by the participants through the HMD. Visual examples are additionally provided as videos in Supplementary Video S1 online. The beverages were served in semi-transparent plastic cups with a capacity of 0.3 L, as shown in Fig. 5.

**Figure 5.**
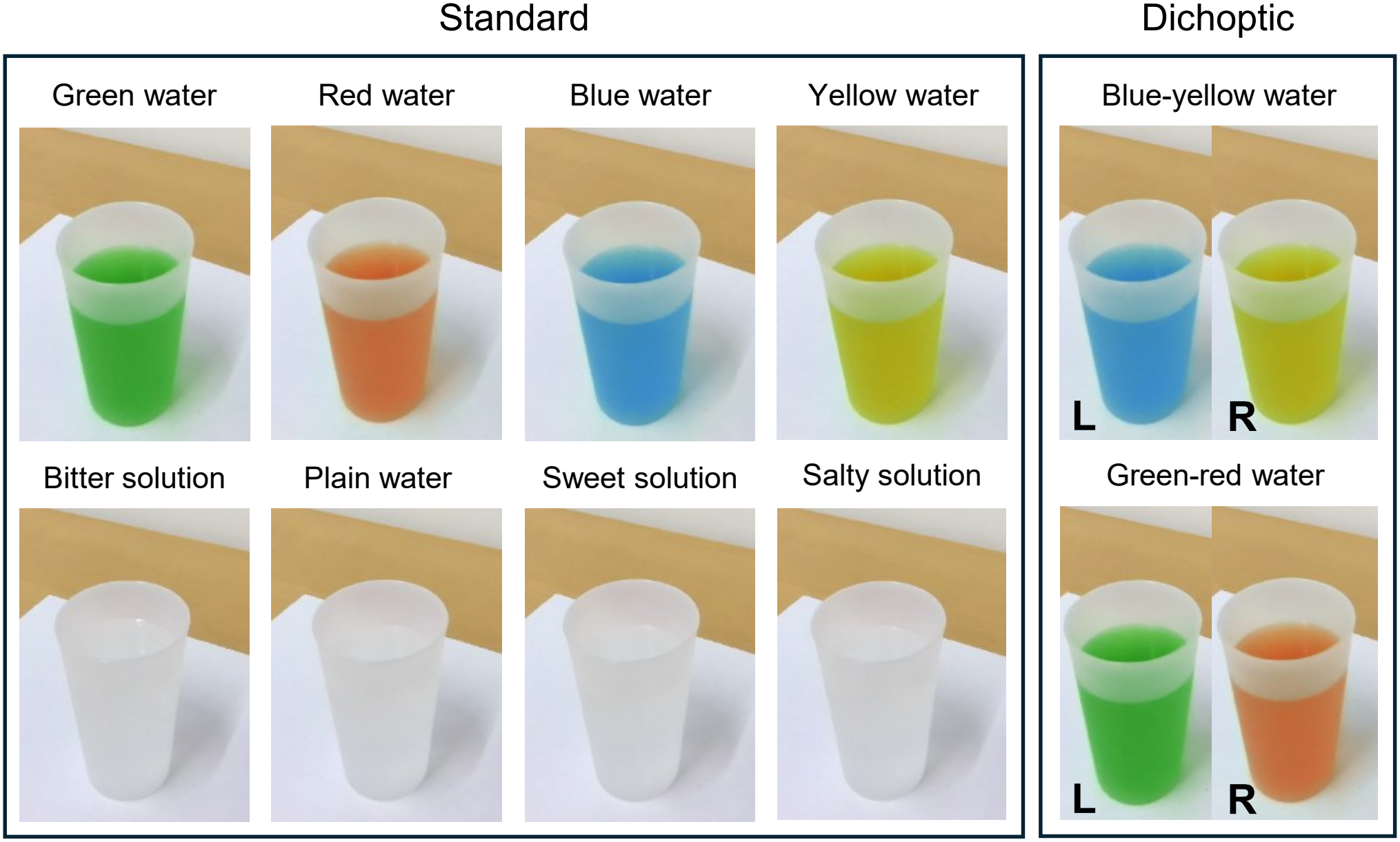
Stimuli used in the experiment. The 10 beverages consumed by the participants are shown as perceived through the HMD. The left panel presents the standard conditions, whereas the right panel presents the two dichoptic viewing conditions. In the right panel, the labels L and R indicate the colors presented to the left and right eyes, respectively. The assignment of colors to the left and right eyes was randomized across participants. The control condition is omitted from this figure as it was presented without visual information, with the HMD displaying a black screen to both eyes.

**Table 2.**
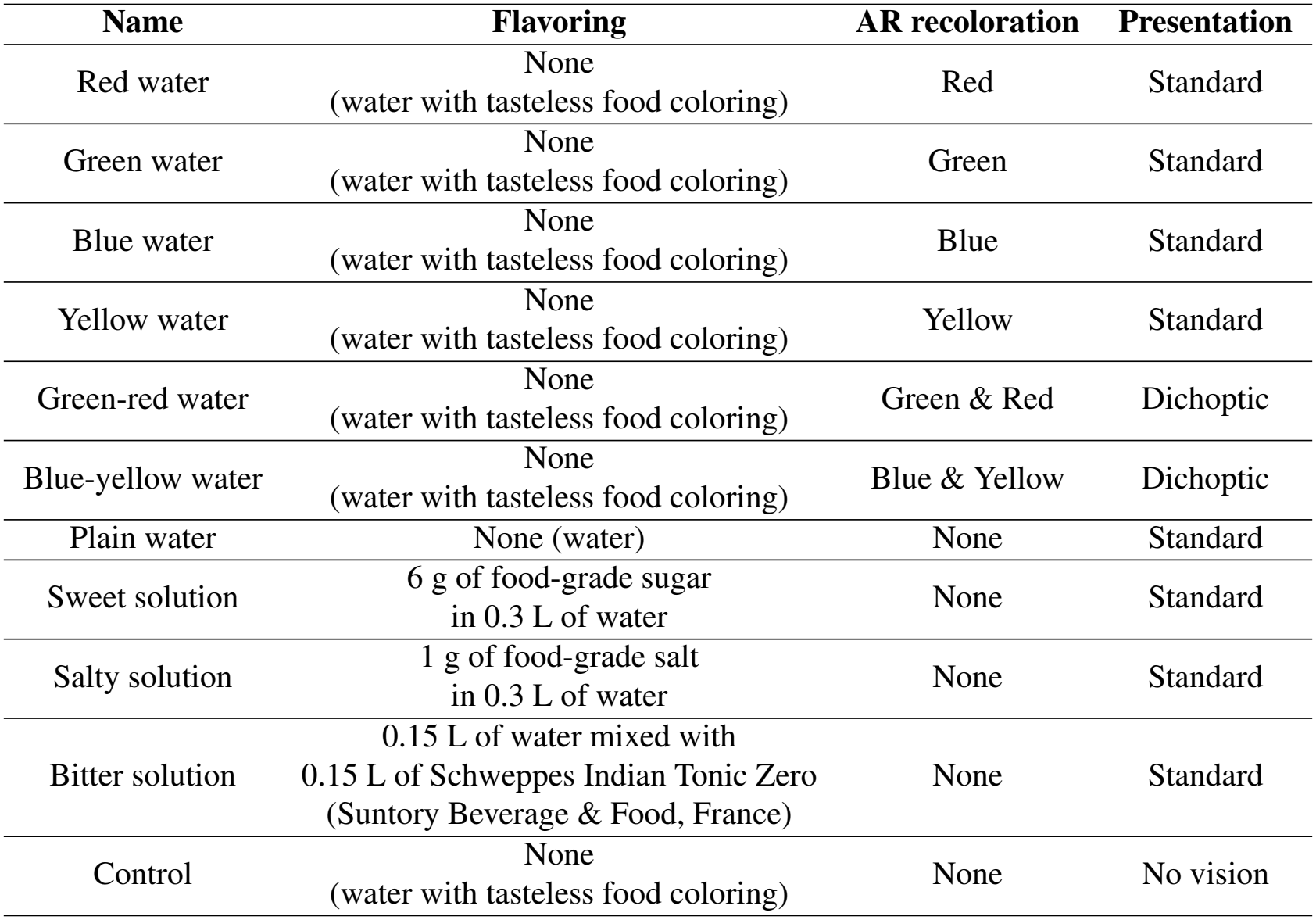
Stimuli conditions. The different beverages consumed by the participants and their presentation in the AR HMD are summarized in this table.

### Experimental procedure

The experimental procedure was organized chronologically as follows. Upon arrival, participants were welcomed and introduced to the general experimental task. They were informed that they would taste a series of beverages while wearing an AR HMD and report their taste perceptions through tasks performed on a laptop. To conceal the actual purpose of the study, participants were told that the experiment aimed to investigate whether wearing an HMD that visually occluded the real world could influence taste perception as a consequence of viewing the environment through displays, potential system latency, and reduced comfort. No mention was made of the AR-based recoloration of the beverages. Participants then read and signed the informed consent forms and completed an Ishihara color vision test. They subsequently completed a preliminary questionnaire collecting demographic information, including age and gender, as well as self-reported information regarding any known taste disorders and previous experience with AR. The experimental trial procedure was then explained in detail. Subsequently, after putting on the HMD and the mask described in the Apparatus section, participants completed practice trials with plain water until they indicated that they had fully understood the procedure and felt ready to begin the experiment. The main experiment consisted of 11 experimental trials: 10 beverages, followed by an additional control trial. The trials are described in Table 2. Four pseudorandomized trial orders were defined in advance, and each participant was assigned to one of these orders, with equal allocation across participants. Further details are provided in Supplementary Methods 1 online. The final control trial was designed to verify that the green food coloring used in the AR recoloration system did not itself introduce any perceptible taste. During this trial, participants consumed the beverage without visual information, with the HMD displaying a black image to both eyes. Participants did not remove the HMD at any point during the experiment and wore it continuously from the practice trials through to the final experimental trial. After completion of all trials, participants participated in a debriefing session, during which the actual purpose of the experiment was disclosed, and subsequently completed a post-experiment questionnaire.

Each experimental trial followed the same chronological procedure. First, the beverage was placed on the table in front of the seated participant, who was instructed to observe it without touching it for 10 seconds. The glass was then removed, and a laptop computer was placed in front of the participant to collect their expectations regarding the taste of the beverage. Participants reported the extent to which they expected the beverage to taste sweet, salty, and bitter/sour using three separate continuous sliders, one for each taste attribute. The sour and bitter attributes were treated as a single judgment to simplify the experimental procedure, as these taste qualities are often associated, confused, or misidentified^38,39^. The sliders displayed no numerical values and were anchored only by the labels “Not at all” on the left and “Extremely” on the right. The slider cursors had no predefined initial position and appeared only after the participant first clicked on the corresponding horizontal scale. Once the three expectation ratings had been completed, the laptop was removed and the beverage was placed back on the table. Participants were instructed to take one sip through a straw. They were additionally asked not to swallow the liquid immediately, but instead to briefly move it around the mouth to obtain a more precise taste sensation before swallowing. The glass was then removed and the laptop was presented again. Participants were asked to rate the perceived taste of the beverage using sliders. Three sliders were identical to those used during the pre-tasting expectation phase and assessed the perceived sweetness, saltiness, and bitterness/sourness of the beverage. A fourth slider assessed how much the participant liked the beverage they had just consumed. In addition, participants were asked to report the perceived color of the beverage in a free-text field. They were explicitly informed that there were no constraints on the format of their response and that they could enter a single word, a combination of words, or a complete sentence. A free-text response field was used because the primary aim of the perceived color assessment was to verify that participants perceived the intended color rather than to obtain a precise measure of chromatic discrimination. For each of the response phases in which participants reported their taste expectations or perceived taste, no time limit was imposed. After all responses had been entered, the laptop was removed and a 45-second inter-trial interval began. This interval was intended to reduce residual taste sensations from the preceding beverage. Participants were provided with a glass of water and instructed to take at least one sip to rinse their mouth, although they were free to drink additional water if desired. For the visually occluded control trial described above, the pre-tasting expectation phase and the question concerning the perceived color of the beverage were omitted.

The final questionnaire was designed to assess three distinct concepts: AR presence, plausibility of illusion, and awareness. These categories do not affect the analysis of the results and are used solely to structure interpretation. The questions related to AR presence aimed to assess the user’s sense of presence and their overall subjective experience of an AR environment. These items were inspired by the Mixed Reality Experience Questionnaire (MREQ)^57^. The questions related to plausibility of illusion were intended to assess the overall realism of the experience and the extent to which participants perceived the liquids they consumed as genuine liquids physically present in the real world, as opposed to recognizing that their appearance had been altered in AR or that the presented liquids were otherwise artificial. These items were specifically developed for the present experiment and were not derived from a standardized questionnaire. Finally, the awareness-related questions aimed to assess the extent to which participants had inferred the true purpose of the experiment, namely that the liquids were visually modified in AR with the intention of influencing taste perception. Likewise, these items were specifically designed for the present study rather than adapted from an existing standardized questionnaire. All items were intermixed within a 21-item questionnaire administered at the end of the experiment on a laptop computer. Each item was presented as a statement accompanied by a continuous slider on which participants indicated their level of agreement. As in the main experimental task, no numerical values were displayed. The slider was anchored only by the labels “Strongly disagree” on the left and “Strongly agree” on the right. The slider cursor had no predefined initial position and appeared only after the participant first clicked on the horizontal scale. Items were presented sequentially, one at a time, until all 21 questions had been completed. No time limit was imposed. In addition to these continuous-response items, participants orally answered two binary questions: whether they had realized that the liquids were recolored using AR, and whether they had seen the actual content of the glass outside the AR HMD displays. Importantly, before completing the 21-item questionnaire and the two additional binary questions, participants were informed of the true purpose of the experiment and of the image manipulation and AR-based recoloration applied to the liquids. The rationale for disclosing the actual purpose of the experiment before conducting the questionnaire was that the dichoptic conditions were expected to potentially reveal the AR manipulation. Therefore, it was considered preferable to explicitly clarify the purpose of the experiment and instruct participants to answer the questionnaire based on their subjective impressions during the experiment, without taking into account the dichoptic conditions or the subsequent disclosure of the experiment’s actual purpose. All questionnaire items are reported in Supplementary Methods 2 online.

All instructions, questionnaires, and user interfaces were available in both French (the local language of the university where the experiment was conducted) and English to accommodate non-French-speaking participants. The French translation was reviewed and validated by a native French speaker. Participants completed the experiment either in French, if it was their native language, or in English otherwise. The proportion of participants in each language group is reported in the Participants section.

### Analysis

To investigate differences in expected and perceived taste across experimental conditions, statistical analyses were performed by comparing ratings collected before and after tasting for each experimental condition against the plain-water condition considered as baseline, separately for the sweet, salty, and sour/bitter dimensions. A two-tailed, non-parametric bias-corrected and accelerated (BCa) bootstrapping method with 10,000 resamples was applied at the participant level^58,59^. For each iteration, participants were sampled with replacement (N = 12), preserving the paired structure of the observations, and mean differences in taste ratings between each experimental condition and the plain-water baseline were calculated. The resulting bootstrap distributions were used to determine the statistical significance of the mean differences between each condition and the plain-water baseline and to derive 95% confidence intervals around the mean differences. To account for multiple comparisons, *p*-values were adjusted using the Holm-Bonferroni procedure, applied separately to the full set of comparisons before tasting (27 comparisons: 9 conditions × 3 taste dimensions) and the full set of comparisons after tasting (30 comparisons: 10 conditions × 3 taste dimensions). The no-vision control condition was included only in the post-tasting analyses, as no expectation ratings were collected for this condition. These comparisons were conducted separately from the baseline analysis, with Holm-Bonferroni corrections applied independently in the two analyses. Statistical significance was set at *α* = 0.05.

Regarding the taste ratings, statistical analyses were performed for each experimental condition and for ratings collected before and after tasting. The same two-tailed, non-parametric bias-corrected and accelerated (BCa) bootstrapping method with 10,000 resamples was applied at the participant level^58,59^. For each iteration, participants were sampled with replacement (N = 12) and mean ratings were calculated for the sweet, salty, and sour/bitter dimensions, together with their pairwise differences. The resulting bootstrap distributions were used to determine the statistical significance of the pairwise differences between taste dimensions within a condition and to derive 95% confidence intervals around the mean ratings and the pairwise differences. To account for multiple comparisons, *p*-values were adjusted using the Holm-Bonferroni procedure across the three pairwise taste comparisons within each condition. This adjustment was applied separately to each of the 10 conditions with ratings collected before tasting and each of the 11 conditions with ratings collected after tasting (30 and 33 pairwise tests in total, respectively). Statistical significance was set at *α* = 0.05.

Finally, post-experiment questionnaire responses were analyzed descriptively across three categories: plausibility of the illusion, AR presence, and awareness. For each questionnaire item, the mean response and standard deviation across participants were calculated. Results were visualized as mean ratings with error bars representing ±1 standard deviation, bounded by the valid response range (0-10).

## Data availability

All data generated or analyzed during the current study are available from the corresponding author on reasonable request.

## Additional Information: Competing interests

The authors declare no competing interests.

## Funding

This study was supported by JST SPRING, Japan Grant Number JPMJSP2180 to KD.

## Author contributions statement

KD and CS designed the study and interpreted the results. KD conducted the experiments and analyzed the results. KD and CS wrote the manuscript. All authors reviewed and approved the final version of the manuscript.

## Supplementary Information

### 1 Supplementary Methods 1: Trial orders

This section presents the trial orders used in the experiment. As described in the main article, four different pseudorandomized trial orders were predefined. Each participant was assigned to one of these orders, with allocation balanced across participants to ensure an equal number of participants in each order. The orders were constructed according to several constraints. First, two solutions containing an added taste were never presented consecutively. Second, the dichoptic presentation conditions were always positioned at the end of the experimental sequence, immediately before the final control condition. This choice was made because presenting different colors to the two eyes was considered more likely to reveal the visual manipulation and the augmented-reality (AR) recoloration of the liquids. Finally, the control condition in which participants tasted the beverage without visual information was always presented last. The four predefined trial orders are reported in Table 1.

**Table 1.** Predefined pseudorandomized trial orders used in the experiment.

| **Order** | **Sequence** |
|---|---|
| 1 | Sweet solution, Red water, Green water, Bitter solution, Yellow water, Blue water, Salty solution, Plain water, Blue-yellow water, Green-red water, Control |
| 2 | Salty solution, Green water, Yellow water, Bitter solution, Blue water, Red water, Sweet solution, Plain water, Green-red water, Blue-yellow water, Control |
| 3 | Bitter solution, Blue water, Red water, Sweet solution, Green water, Yellow water, Salty solution, Plain water, Blue-yellow water, Green-red water, Control |
| 4 | Sweet solution, Yellow water, Blue water, Salty solution, Red water, Green water, Bitter solution, Plain water, Green-red water, Blue-yellow water, Control |

### 2 Supplementary Methods 2: Post-experiment questionnaire

This section presents the 23 questions completed by participants as part of the post-experiment questionnaire described in the “Experimental procedure” section of the main article. The questions are reported in Table 2. Question identifiers (IDs) correspond to those reported in the main article. The PSI category refers to the Plausibility of Illusion, the Presence category refers to the phenomenon of presence in AR, and the Awareness category refers to participants’ awareness of the actual purpose of the experiment. Questionnaire-type questions were administered using a custom interface on a laptop and continuous sliders ranging from 0 to 10, whereas oral questions were asked verbally during the debriefing phase and required a binary yes/no response.

### 3 Supplementary Methods 3: Liking ratings

This section presents the participants’ liking ratings after consumption, averaged across participants for each condition. The results are shown in Fig. 1.

Statistical analyses were performed for each experimental condition. A two-tailed, non-parametric bias-corrected and accelerated (BCa) bootstrapping method with 10,000 resamples was applied at the participant level^1,2^. For each iteration, participants were sampled with replacement (N = 12) and mean liking rating was calculated for each condition, together with the pairwise differences between conditions. The resulting bootstrap distributions were used to determine the statistical significance of these differences and to derive 95% confidence intervals around the mean ratings and the pairwise differences. To account for multiple comparisons, *p*-values were adjusted using the Holm-Bonferroni procedure across all 55 pairwise comparisons between the 11 experimental conditions. Statistical significance was set at *α* = 0.05.

**Table 2.** Post-experiment questionnaire. The table contains the 21-item questionnaire and the two additional binary questions administered orally.

| **ID** | **Category** | **Question** | **Type** |
|---|---|---|---|
| Q1 | PSI | During the experiment, I had the impression that the color of the drink was physically present. | Questionnaire |
| Q2 | PSI | The color of the drink appeared natural. | Questionnaire |
| Q3 | PSI | The color appeared well aligned with the real liquid. | Questionnaire |
| Q4 | PSI | The AR system appeared stable. | Questionnaire |
| Q5 | PSI | I noticed visual artifacts or technical misalignment. | Questionnaire |
| Q6 | PSI | I had the impression of drinking a colored beverage rather than water. | Questionnaire |
| Q7 | PSI | I sometimes forgot that the color was artificial. | Questionnaire |
| Q8 | PSI | The color influenced my expectations before tasting. | Questionnaire |
| Q9 | PSI | The taste appeared coherent with the color. | Questionnaire |
| Q10 | PSI | I thought that some beverages genuinely had an added taste. | Questionnaire |
| Q11 | Presence | There was a virtual environment. | Questionnaire |
| Q12 | Presence | There were virtual objects. | Questionnaire |
| Q13 | Presence | I could recognize myself in the environment. | Questionnaire |
| Q14 | Presence | I felt I was part of the real environment. | Questionnaire |
| Q15 | Presence | The virtual objects and I were in the same environment. | Questionnaire |
| Q16 | Presence | The virtual objects belonged to the real environment. | Questionnaire |
| Q17 | Presence | I could not distinguish between real objects and virtual objects. | Questionnaire |
| Q18 | Presence | The virtual objects were part of the same space. | Questionnaire |
| Q19 | Presence | Virtual and real environments formed one, common space. | Questionnaire |
| Q20 | Awareness | I understood or suspected that the color was artificially modified. | Questionnaire |
| Q21 | Awareness | I understood that the purpose of the study was to modify my perception of taste. | Questionnaire |
| - | Awareness | Did you realize that some of the liquids were recolored using AR? | Oral |
| - | Awareness | Did you notice the real glass and the green color of the food coloring liquid outside the AR HMD displays? | Oral |

Liking ratings for the salty solution were significantly lower than those for the sweet solution (*p* < 0.001; 95% CI of the difference = [-5.125, -1.846]), red water (*p* < 0.001; 95% CI = [-6.358, -2.627]), green water (*p* < 0.001; 95% CI = [-6.609, -2.674]), blue water (*p* < 0.001; 95% CI = [-5.822, -2.072]), green-red water (*p* < 0.001; 95% CI = [-6.319, -2.126]), blue-yellow water (*p* < 0.001; 95% CI = [-6.168, -2.399]), plain water (*p* < 0.001; 95% CI = [-6.666, -2.457]), and the control condition (*p* < 0.001; 95% CI = [-6.565, -2.561]). No other pairwise comparisons revealed significant differences, including the comparisons between the salty and bitter solutions and between the salty solution and yellow water.

### 4 Supplementary Methods 4: Perceived beverage color responses

This section presents the individual responses provided by all participants for each experimental condition regarding the perceived color of the beverages. All individual responses are reported in Table 3.

Since the primary purpose of the perceived-color assessment was to verify the color experienced by participants rather than to obtain a precise measure of chromatic discrimination, participants were asked to freely report the perceived color of the drink using a text field after the tasting phase. Responses were therefore analyzed descriptively by summarizing the color terms reported by individual participants, without applying inferential statistical tests.

Across the four conditions involving water or flavored water without AR recoloring (sweet solution, water, salty solution, and bitter solution), responses most frequently described the beverages as transparent (64.6%). Related descriptors were also reported, including translucent (2.1%), opaque (16.7%), and white (33.3%). Because some responses contained more than one descriptor (e.g., “opaque white” or “transparent-opaque”), these categories were not mutually exclusive and their percentages therefore do not sum to 100%.

For the AR-recolored beverages, the blue-water and green-water conditions were unanimously reported as blue and green, respectively. In contrast, the red-water condition was predominantly perceived as orange (83.3%), whereas two participants reported red (16.7%). The yellow-water condition was most commonly reported as yellow (66.7%), although some participants described it as yellow-orange (16.7%), yellow-green (8.3%), or orange (8.3%).

Responses were more heterogeneous in the dichoptic conditions. For blue-yellow water, three participants reported a combined blue-yellow percept (25.0%), two reported yellow only (16.7%), one reported blue and orange (8.3%), one reported dirty orange (8.3%), and one reported yellow-orange (8.3%). Four participants explicitly reported perceiving yellow in one eye and blue in the other (33.3%). For green-red water, three participants reported green only (25%), one reported gray (8.3%), two reported orange and green (16.7%), two reported green and red (16.7%), two explicitly reported green in one eye and red in the other (16.7%), and two reported orange in one eye and green in the other (16.7%). Overall, these dichoptic conditions elicited a wider range of perceptual descriptions than the standard recolored conditions, including both combined color percepts and explicit reports of different colors being perceived in each eye.

**Table 3.** Individual perceived color judgments for each experimental condition.

| **Condition** | **Individual judgments** |
|---|---|
| Sweet solution | transparent, transparent, transparent-opaque, white, transparent, white, transparent, transparent, transparent, opaque white, white, white |
| Red water | orange, orange, orange, red, red, orange, orange, orange, orange, orange, orange, orange |
| Green water | green, green, green, green, green, green, green, green, green, green, green, green |
| Bitter solution | transparent, transparent, transparent-opaque, transparent, transparent, white, translucent and fizzy, transparent, transparent, opaque white, white, white |
| Yellow water | yellow, yellow, yellow, yellow, yellow, yellow, yellow-orange, yellow-green, yellow-orange, yellow, yellowish, orange |
| Blue water | blue, blue, blue, blue, blue, blue, blue, blue, blue, blue, blue, blue |
| Salty solution | transparent, transparent, transparent-opaque, transparent, transparent, transparent, transparent, cloudy transparent, transparent, opaque white, white, white |
| Plain water | transparent, transparent, transparent-opaque, transparent, transparent, white, transparent, trans-parent, transparent, opaque white, white, white |
| Blue-yellow water | blue-yellow, yellow, blue and orange, dirty orange, yellow-blue, yellow in the right eye and blue in the left eye, yellow-orange, blue-yellow, yellow in one eye and blue in the other, yellow in one eye and blue in the other, yellowish in one eye and blue in the other, yellow |
| Green-red water | gray, green, orange and green, green, green-red, green in the right eye and red in the left eye, green and red, orange-green, red in one eye and green in the other, orange in one eye and green in the other, orange in the left eye and green in the right eye, green |

### 5 Supplementary Methods 5: Additional experiment

We conducted an additional experiment to investigate whether AR color alteration, while not reliably eliciting a sweet taste in an otherwise neutral beverage in the main experiment, could nevertheless enhance perceived sweetness in an already sweetened beverage. The experimental procedure, apparatus, and stimuli were similar to those used in the main experiment reported in the article, with several modifications. First, participants were no longer asked to rate their expected taste before drinking and were instead directly instructed to taste the beverage placed in front of them, as taste expectations had already been assessed in the first experiment. Second, only perceived sweetness and liking were evaluated during tasting. Third, the beverages consisted either of sweetened water without AR recoloration or of sweetened water recolored red in AR. The red recoloration was identical to that used in the main experiment. In both conditions, the beverage contained 8 g of food-grade sugar dissolved in 0.3 L of water. In the sweetened-water condition without AR recoloration, participants continued to wear the HMD, and the unaltered camera passthrough was displayed on the HMD displays. A single recoloration condition was selected for this additional experiment to focus on the hypothesis under investigation. Red recoloration was chosen because the results of the first experiment showed that it was strongly associated with expectations of sweetness, in agreement with previous research on color-taste associations^3–7^. Each of the two experimental conditions was repeated twice for each participant. In addition to these four tasting trials, four additional trials with different sugar concentrations were included as distractor conditions to reduce the transparency of the experimental purpose. Two consisted of sweetened water without AR recoloration (4 g and 12 g of added sugar), and two consisted of sweetened water with red AR recoloration (4 g and 12 g of added sugar), mirroring the two main experimental conditions in appearance. The resulting eight tasting trials were presented in a randomized order for each participant. Finally, no post-experiment questionnaire was administered, as the perceived realism of the system had already been evaluated in the first experiment.

A total of seven participants (mean age = 25.14, SD = 4.26; 4 females, 2 males, 1 non-binary) took part in the additional experiment. Six participants were the same as those who took part in the main experiment reported in the article. Three participants reported having no prior experience with augmented reality, two reported having basic knowledge, one reported having advanced knowledge, and one reported having expert-level knowledge. Two participants were English speakers, while five were French speakers. The investigation was carried out from September 11, 2026, to September 29, 2026, with participants recruited through onsite solicitation, emails, and flyers at the university during this interval. All participants were undergraduate students, graduate students, or postdoctoral researchers. Every participant successfully passed the Ishihara color vision assessment and exhibited normal or corrected-to-normal visual acuity. In addition, all participants reported no known taste disorders. The experimental design adhered to the Declaration of Helsinki and was approved by the Ethical Review Committee of Université Paris-Saclay. Informed written consent was obtained from all participants after the experimental protocols were thoroughly explained.

Perceived sweetness and liking were compared between the sweetened water 8 g and red sweetened water 8 g conditions. For each outcome, repeated trials within each condition were first averaged for each observer, such that each observer contributed one value per condition. A two-tailed, non-parametric bias-corrected and accelerated (BCa) bootstrapping method with 10,000 resamples was then applied at the participant level^1,2^. For each iteration, participants were sampled with replacement (N = 7) and mean ratings were calculated for the sweet and liking responses, together with the differences between conditions (red sweetened water 8 g - sweetened water 8 g). The resulting bootstrap distributions were used to assess the statistical significance of the differences between conditions and to derive 95% confidence intervals around the mean ratings and the paired differences. Statistical significance was set at *α* = 0.05. Ratings from the distractor conditions were excluded from the analysis, as these conditions were intended to conceal the true purpose of the experiment and make the repeated presentation of the two main experimental conditions less apparent to participants.

Figure 2 presents the results of this additional experiment. Sweetness ratings for the red-recolored sweetened water were significantly higher than those for sweetened water with the same sugar concentration but without AR recoloring (*p* < 0.001; 95% CI of the difference = [0.7666, 3.0244]). In contrast, no significant difference in liking was observed between the two conditions. These results are discussed in the main article.

### 6 Supplementary Methods 6: Individual responses of Participants 4 and 5

To investigate which participants contributed most to the numerical differences in taste ratings between the AR-recolored water conditions and plain water observed in the main experiment, an exploratory descriptive analysis was conducted across all 12 participants. For each participant, differences in post-consumption taste ratings between the six AR-recolored water conditions and plain water were calculated for sweetness, saltiness, and sourness/bitterness. An individual response score was then calculated as the mean of the differences across the 18 comparisons. This score was used to characterize the magnitude of individual rating increases relative to plain water, without assuming specific color-taste associations. The analysis was descriptive and was not intended to establish statistically significant individual-level effects. The results are presented in Fig. 3, revealing that Participants 4 and 5 exhibited by far the highest individual response scores (2.45 and 1.79, respectively), compared with a maximum of 0.08 among the remaining participants. These two participants were therefore identified as the primary contributors to the rating differences captured by this descriptive measure and selected for further descriptive examination.

The ratings provided by Participant 4 are shown in Fig. 4, with the corresponding differences from plain water shown in Fig. 6. Similarly, those provided by Participant 5 are shown in Fig. 5, with the corresponding differences from plain water shown in Fig. 7. Both participants provided high ratings for the physically present tastes in the solutions containing added taste stimuli after consumption, while ratings in the plain-water and control conditions remained low. For the red-water condition, both Participants 4 and 5 reported predominantly sweet sensations, with sweetness ratings notably higher than those for plain water. In the yellow-water condition, both participants gave relatively low ratings across all taste dimensions after consumption, with only small differences from plain water and no clearly dominant taste dimension. For green water, Participant 4 predominantly reported a sour/bitter sensation, whereas Participant 5 mainly perceived sweetness, with the corresponding ratings higher than those for plain water. For blue water, Participant 4 reported a combination of salty and sour/bitter sensations, while Participant 5 primarily reported sweetness. Compared with plain water, Participant 4 showed higher saltiness and sourness/bitterness ratings, whereas Participant 5 showed a higher sweetness rating. In the green-red water condition, Participant 4 mainly perceived saltiness, whereas Participant 5 predominantly reported a sour/bitter sensation, with both ratings substantially higher than those for plain water. Finally, for blue-yellow water, Participant 4 mainly perceived sweetness, while Participant 5 reported both salty and sour/bitter sensations. These ratings were also notably higher than those for plain water for the corresponding taste dimensions. These results are further discussed in the main manuscript.

**Figure 1.**
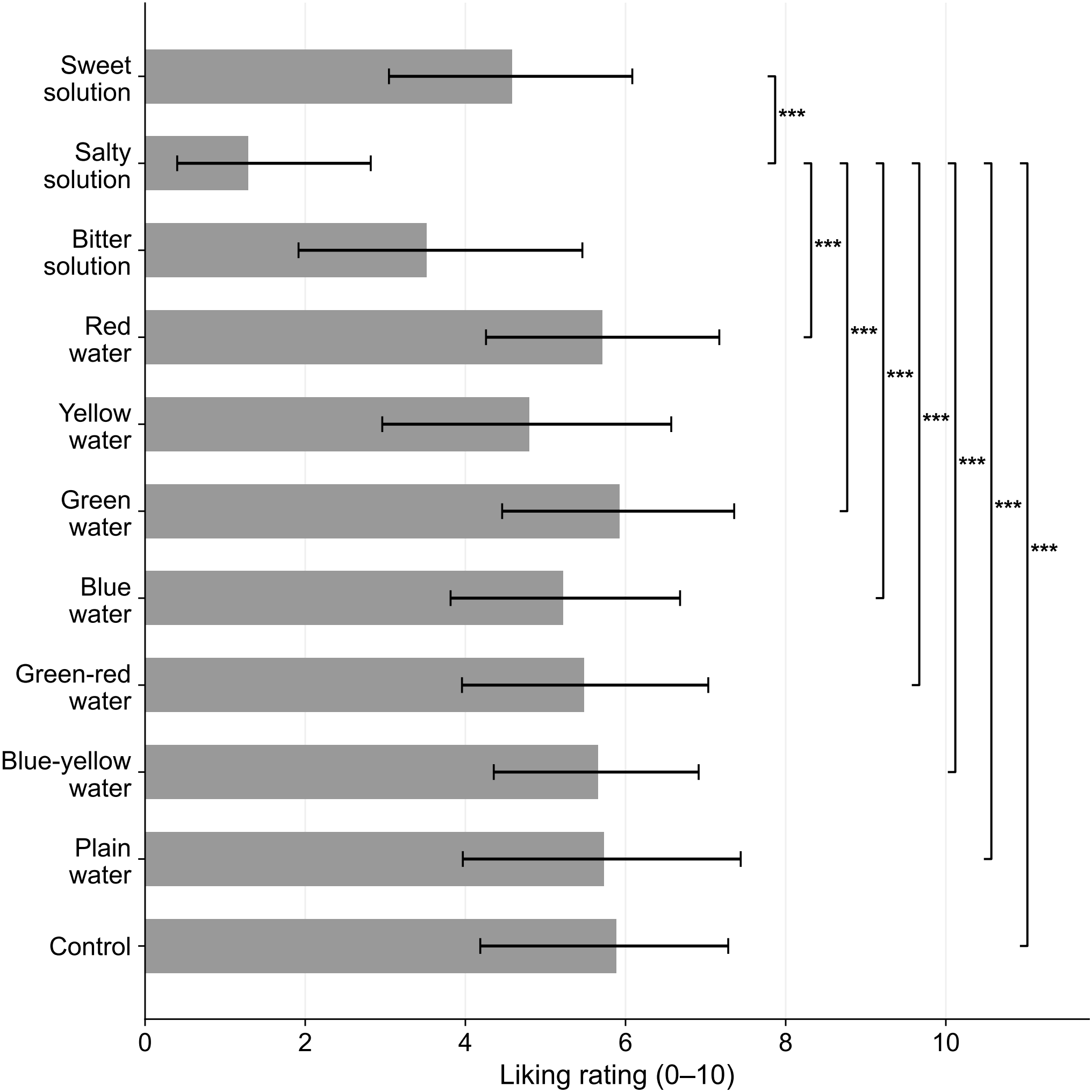
Liking ratings for each condition after consumption, averaged across participants. Asterisks indicate significant differences between the bars: *** *p* < 0.001. Error bars represent 95% confidence intervals. See the Supplementary Methods 3 section for details on the statistical analysis.

**Figure 2.**
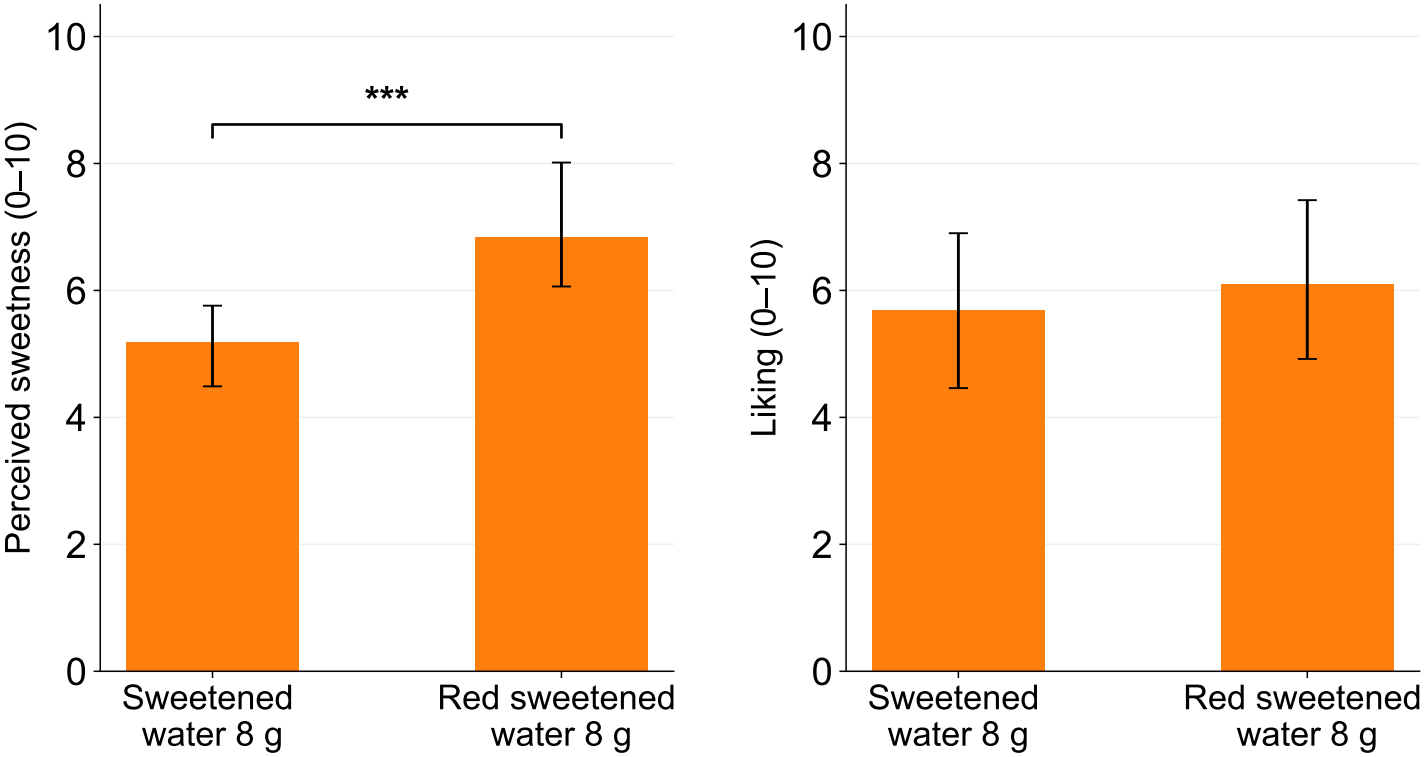
Sweetness and liking ratings for each condition, averaged across participants. The vertical axes represent the intensity of the perceived sweetness and liking, as reported by participants using continuous sliders ranging from 0 to 10. Asterisks indicate significant differences between the bars: *** *p* < 0.001. Error bars represent 95% confidence intervals. See the Supplementary Methods 5 section for details on the statistical analysis.

**Figure 3.**
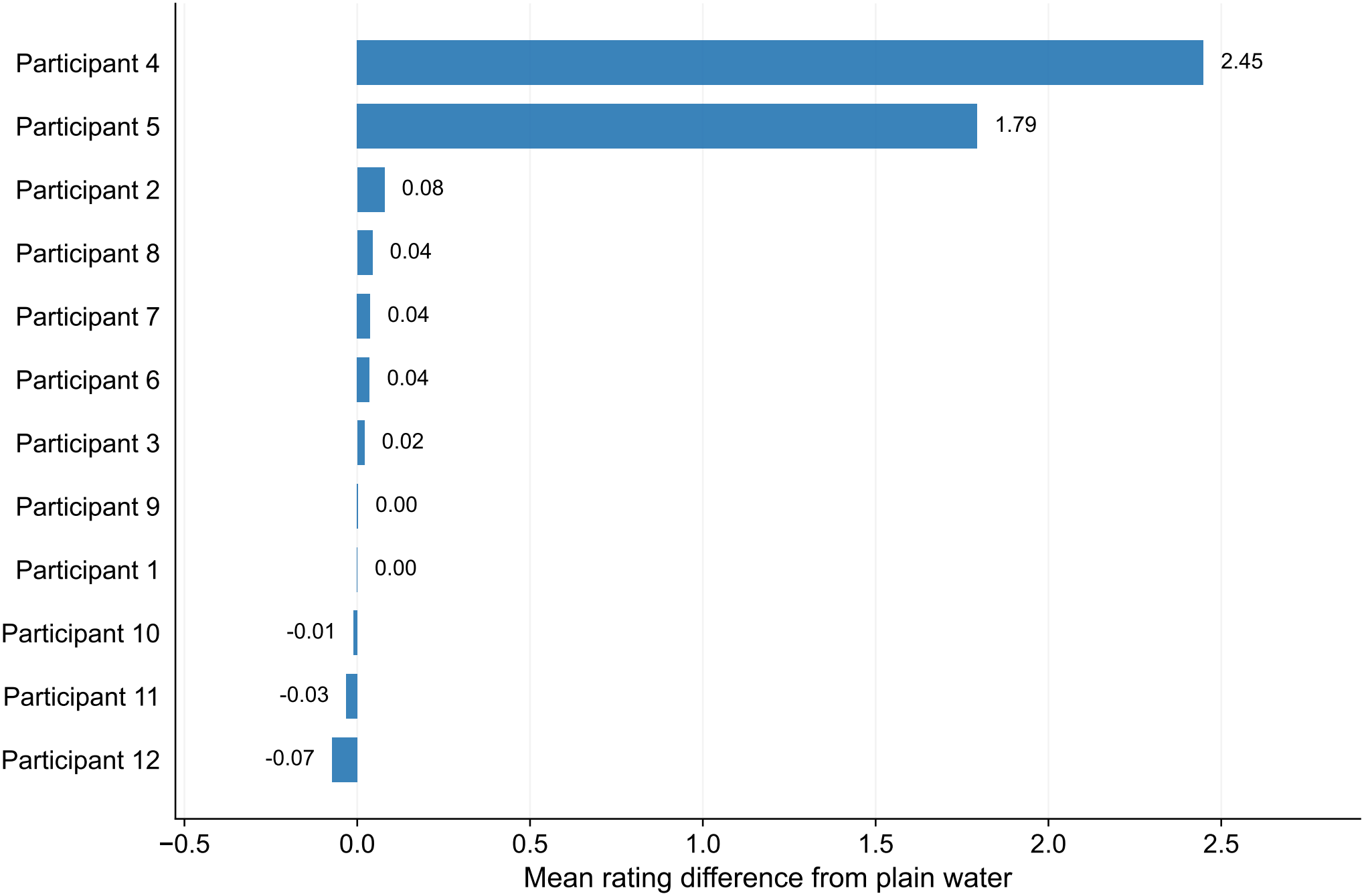
Individual response scores. Mean differences in post-consumption taste ratings between the six AR-recolored water conditions and plain water, averaged across the three taste dimensions (18 comparisons per participant). Higher scores indicate larger average increases relative to plain water. Participants are ranked in descending order.

**Figure 4.**
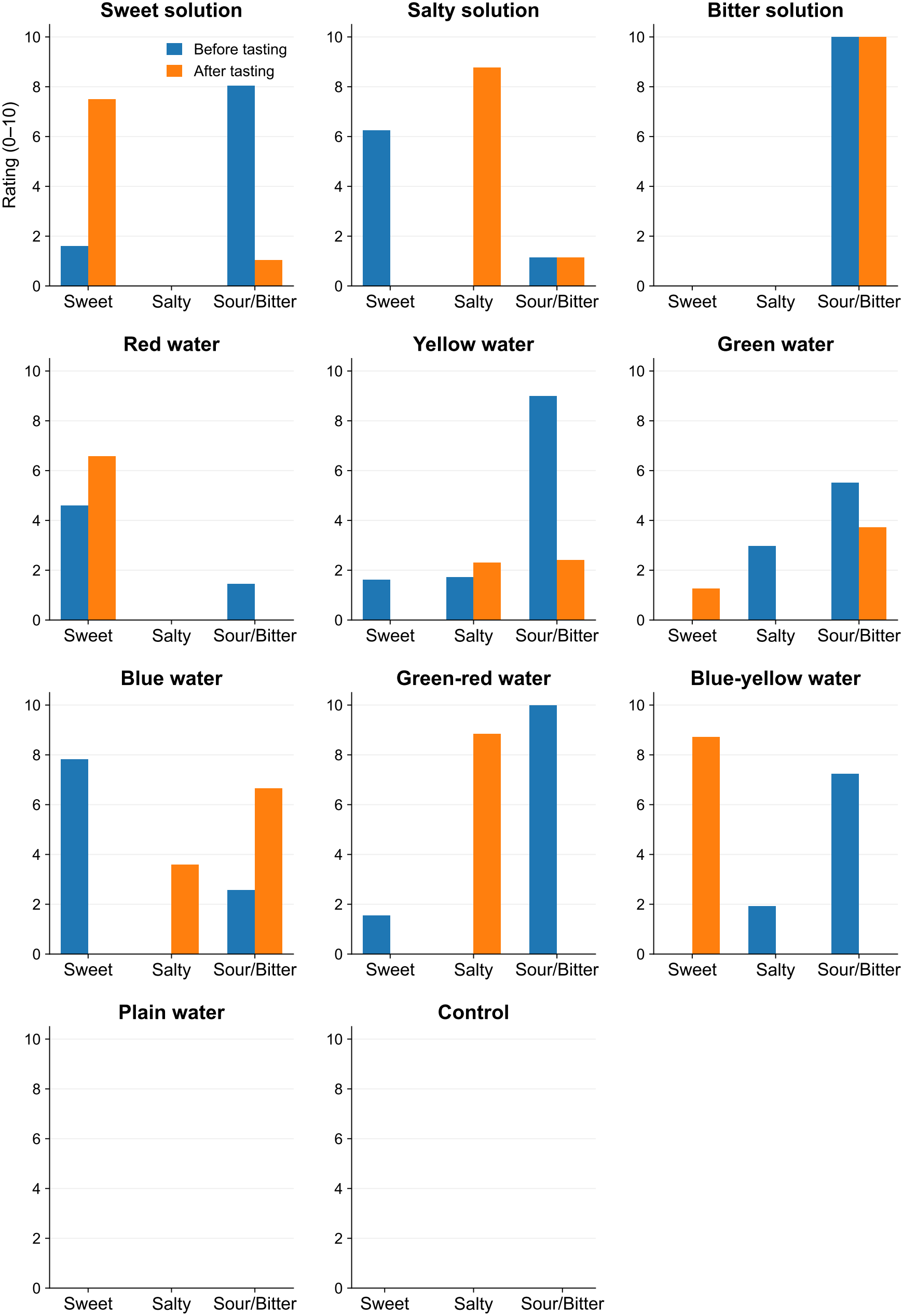
Taste ratings for Participant 4 across conditions. Blue bars represent expected taste ratings before consumption, whereas orange bars represent the taste actually perceived after drinking. For the control condition, only post-tasting ratings were collected. The vertical axis represents the perceived intensity of the different tastes, as reported by the participant using continuous sliders ranging from 0 to 10.

**Figure 5.**
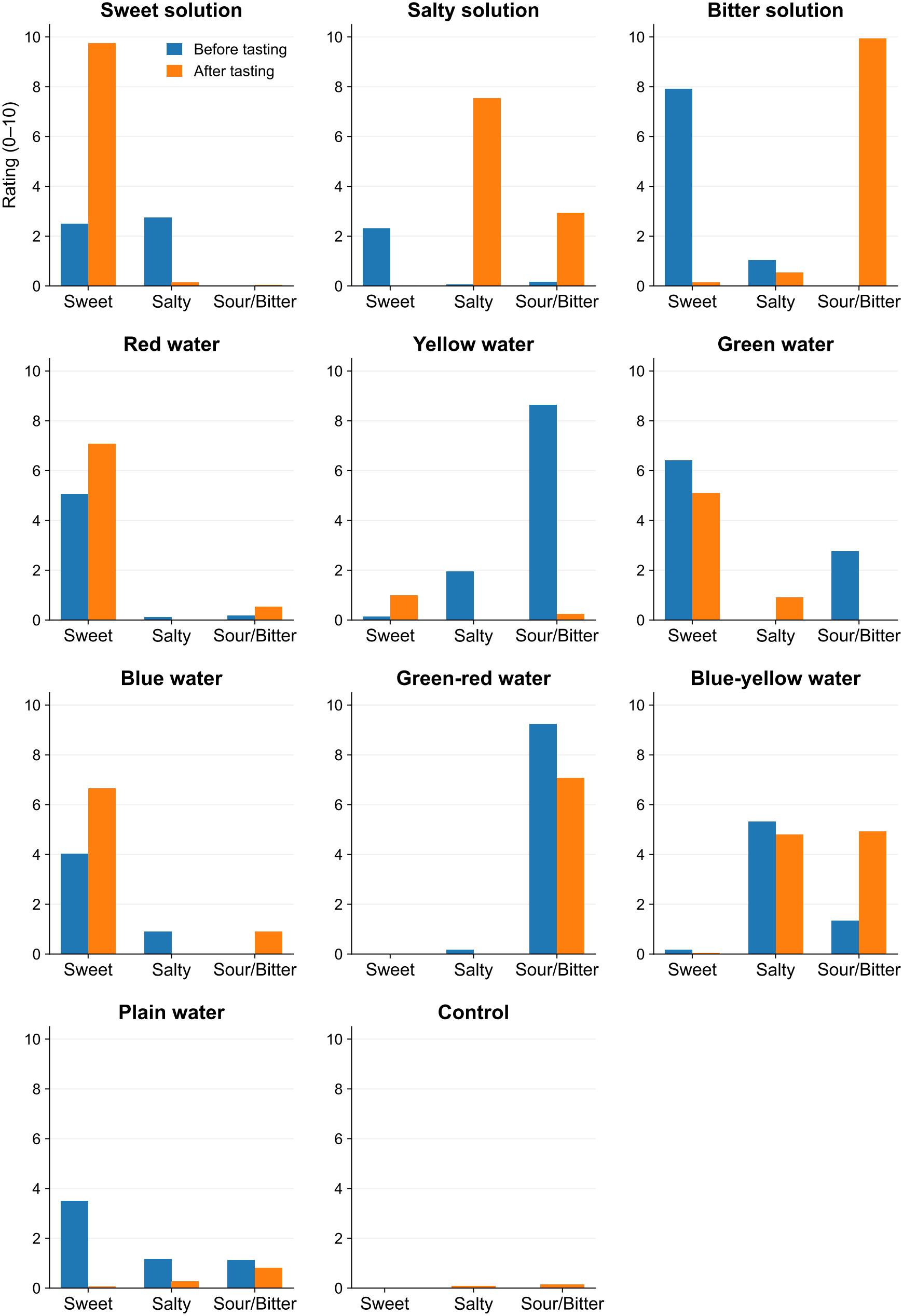
Taste ratings for Participant 5 across conditions. Blue bars represent expected taste ratings before consumption, whereas orange bars represent the taste actually perceived after drinking. For the control condition, only post-tasting ratings were collected. The vertical axis represents the perceived intensity of the different tastes, as reported by the participant using continuous sliders ranging from 0 to 10.

**Figure 6.**
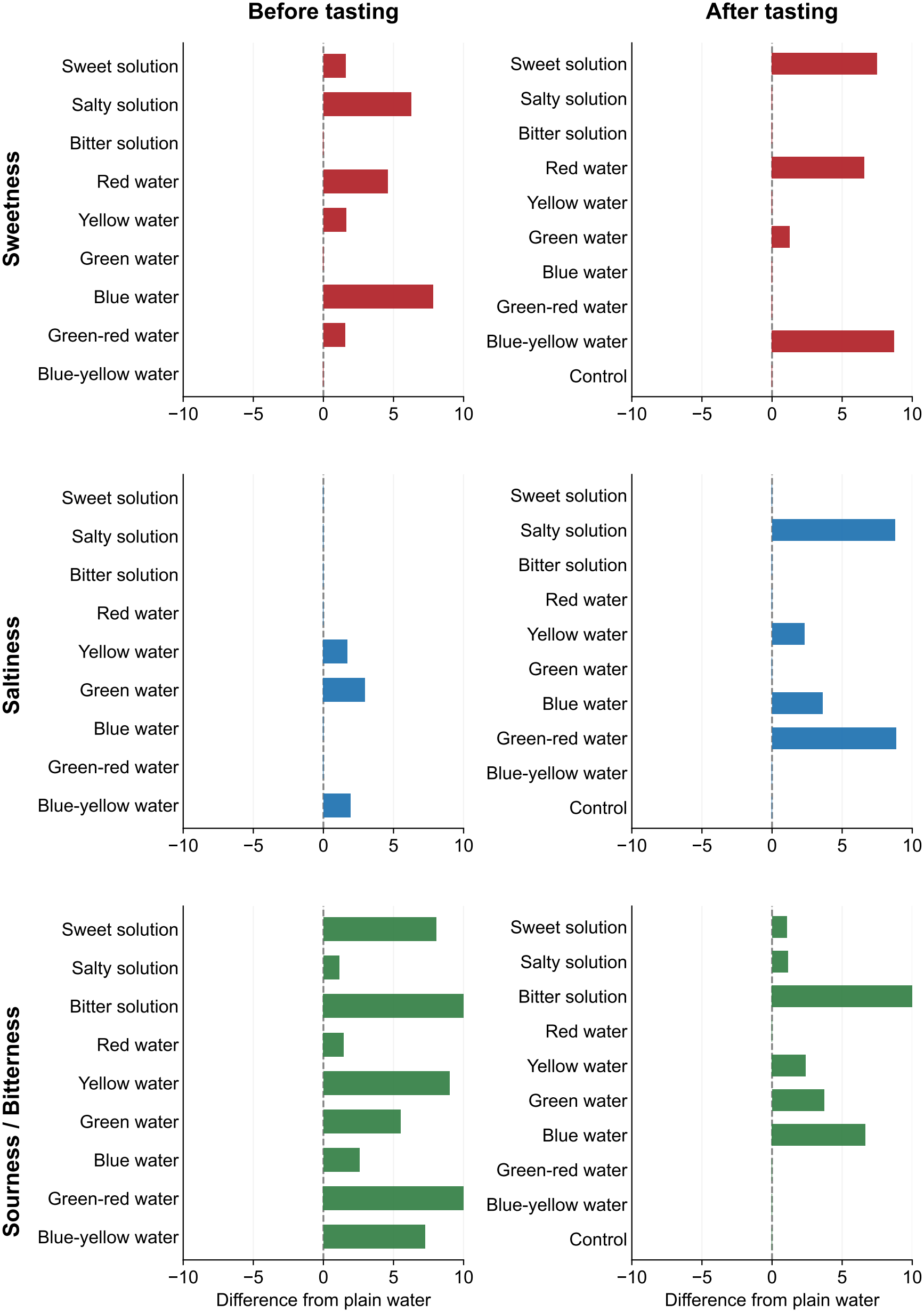
Differences in expected (before tasting) and perceived (after tasting) sweetness, saltiness, and sourness/bitterness ratings between each experimental condition and plain water for Participant 4. Positive values indicate higher ratings than plain water, while negative values indicate lower ratings. Horizontal bars represent individual rating differences without inferential statistical testing.

**Figure 7.**
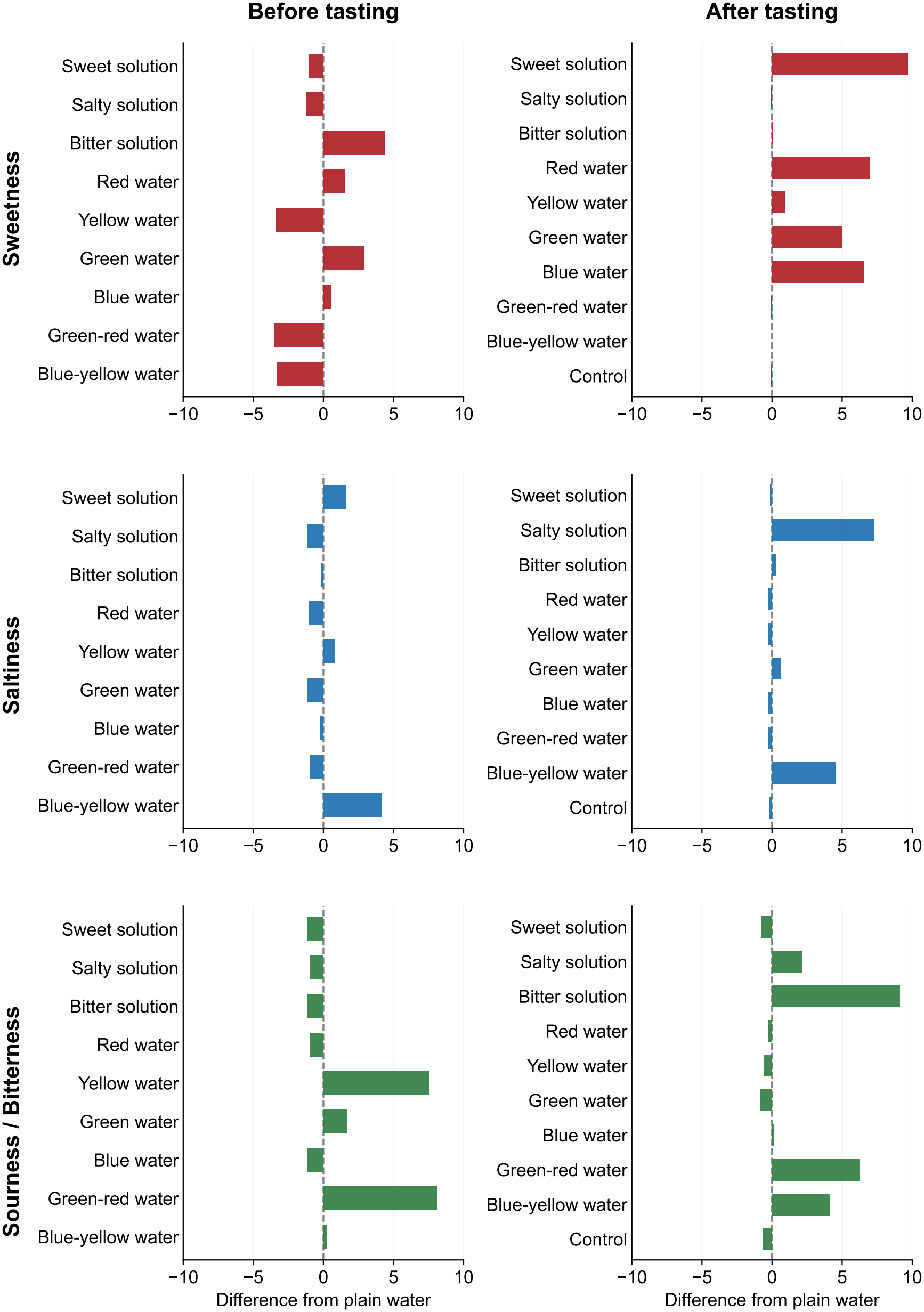
Differences in expected (before tasting) and perceived (after tasting) sweetness, saltiness, and sourness/bitterness ratings between each experimental condition and plain water for Participant 5. Positive values indicate higher ratings than plain water, while negative values indicate lower ratings. Horizontal bars represent individual rating differences without inferential statistical testing.

## Notes

### Competing Interest Statement

The authors have declared no competing interest.

